# A conserved secreted extracellular LRR protein buffers plant peptide signaling

**DOI:** 10.64898/2026.12.08.772297

**Authors:** Moutasem Omary, Irene Guzmán-Benito, Alberto Caregnato, Gijeong Kim, Alice Boussaroque, Michael Hothorn, Niko Geldner, Kyle W. Bender, Cyril Zipfel

## Abstract

Cell-surface receptor kinases (RKs) perceive extracellular cues to coordinate development, growth, and environmental adaptation. Most leucine-rich repeat RKs (LRR-RKs) rely on ligand-induced heteromerization with SOMATIC EMBRYOGENESIS RECEPTOR KINASE (SERK) co-receptors for activation. Here, we characterize SISTER TO SERK (STS) proteins, a family of secreted apoplastic LRR proteins that resemble SERK ectodomains and form a sister clade to the SERKs, already distinct before bryophytes diverged from vascular plants. Using affinity-enrichment proteomics, we identified STS1 as a component of the PEP1 RECEPTOR 1 (PEPR1) receptor complex. STS1 binds the ligand-bound ectodomains of PEPR1 and other LRR-RKs directly, and competitively inhibits recruitment of the co-receptor SERK3/BRI1-ASSOCIATED KINASE 1 (BAK1). *sts1* loss-of-function mutants are hypersensitive to the PEPR1 ligand AtPep1 and more resistant to the bacterium *Pseudomonas syringae*. We further show that STS1 binds SCHENGEN3 (SGN3), another LRR-RK subfamily-XI member, and attenuates responsiveness to its ligand CASPARIAN STRIP INTEGRITY FACTOR 2 (CIF2). These results identify STS1 as a conserved secreted LRR protein that buffers plant peptide signaling by interfering with SERK co-receptor recruitment.

## Introduction

Plants continuously monitor their environment through a diverse array of cell-surface leucine-rich repeat receptor kinases (LRR-RKs) that perceive extracellular ligands and transduce signals to regulate immunity, growth, and development^1,2^. A defining feature of LRR-RK activation is the ligand-induced assembly of multi-component receptor complexes, in which RKs recruit co-receptors to initiate intracellular signaling cascades^3,4^. Among the best-characterized co-receptors are members of the SOMATIC EMBRYOGENESIS RECEPTOR KINASE (SERK) family, which associate with a broad range of LRR-RKs, including the immune receptors FLAGELLIN SENSING 2 (FLS2), EF-TU RECEPTOR (EFR), MALE DISCOVERER 1-INTERACTING RECEPTOR-LIKE KINASE 2 (MIK2), and PEP1 RECEPTOR 1 (PEPR1), as well as the brassinosteroid receptor BRASSINOSTEROID INSENSITIVE 1 (BRI1), to enable ligand-dependent trans-phosphorylation and downstream signaling^5–20^.

PEPR1 and PEPR2 perceive endogenous AtPep danger peptides released during biotic or abiotic stress, and their activation triggers robust responses including reactive oxygen species (ROS) burst, calcium influx, and transcriptional reprogramming^18,20–22^. AtPep-induced PEPR activation also causes root growth inhibition^23^ and accelerates dark-induced leaf senescence, the latter being a PEPR-specific response that is not triggered by bacterial elicitors such as flg22 or elf18^24^. PEPR1 activation depends on BRASSINOSTEROID INSENSITIVE 1-ASSOCIATED KINASE 1 (BAK1, also called SERK3) as co-receptor^10–12,25^. Similarly, the LRR-RK SCHENGEN3 (SGN3; also known as GASSHO1, GSO1) perceives CASPARIAN STRIP INTEGRITY FACTOR (CIF) peptides in a SERK-dependent manner in the root endodermis to monitor Casparian strip integrity and control localized lignin deposition^26–28^. PEPR1/2 and SGN3 belong to the LRR-RK subfamily XI, which contains well-characterized receptors that recognize distinct families of plant peptides involved in growth, development, or stress responses, and generally act through ligand-dependent recruitment of SERK co-receptors^29–31^.

A recent phylogenomic study identified secreted LRR-only proteins closely related to SERK ectodomains, which were hence named SISTER TO SERK (STS) proteins^32^. The *Arabidopsis thaliana* (hereafter Arabidopsis) genome encodes two STS proteins, STS1 (AT5G21090) and STS2 (AT3G43740), but their molecular function remains unknown. Here, we report the identification and characterization of STS1 as a regulator of peptide signaling. Through affinity enrichment mass spectrometry (AE-MS), *in vitro* binding assays, structural modeling, co-immunoprecipitation (co-IP), and genetic analysis using CRISPR-Cas9-generated loss-of-function alleles, we show that STS1 is recruited to PEPR1 complexes, competes with BAK1 for receptor binding, and negatively regulates both immune and developmental signaling. STS1 also binds the related subfamily-XI receptor SGN3 in a CIF-dependent manner, and regulates the response of the root endodermis to endogenous CIF peptides. Our phylogenetic analysis extends the description of the STS clade, showing that it arose before the divergence of bryophytes from vascular plants and has been retained alongside SERKs across all major land plant lineages. Our work thus identifies STS1 as a regulator of RK-mediated peptide signaling in both immunity and development, most likely acting by competing for the co-receptor interface of its target receptor.

## Results

### STS1 associates with the PEPR1 complex

To identify proteins associating with PEPR1 in a ligand-dependent manner, we performed AE-MS on PEPR1-GFP immunoprecipitated from an Arabidopsis *pepr1 pepr2/RPS5a::PEPR1-GFP* complementation line^23^ following treatment with its ligand, the endogenous danger peptide AtPep1 (Fig. 1a; Supplementary Fig. 1). These analyses recovered multiple SERK proteins, including SERK1, SERK2, BAK1/SERK3 and SERK4/BAK1-LIKE 1 (BKK1), that are established co-receptors of PEPR1^10–12,33^, consistent with ligand-induced co-receptor recruitment. The complete list of enriched and depleted proteins is provided in Supplementary Table 1.

**Fig. 1.**
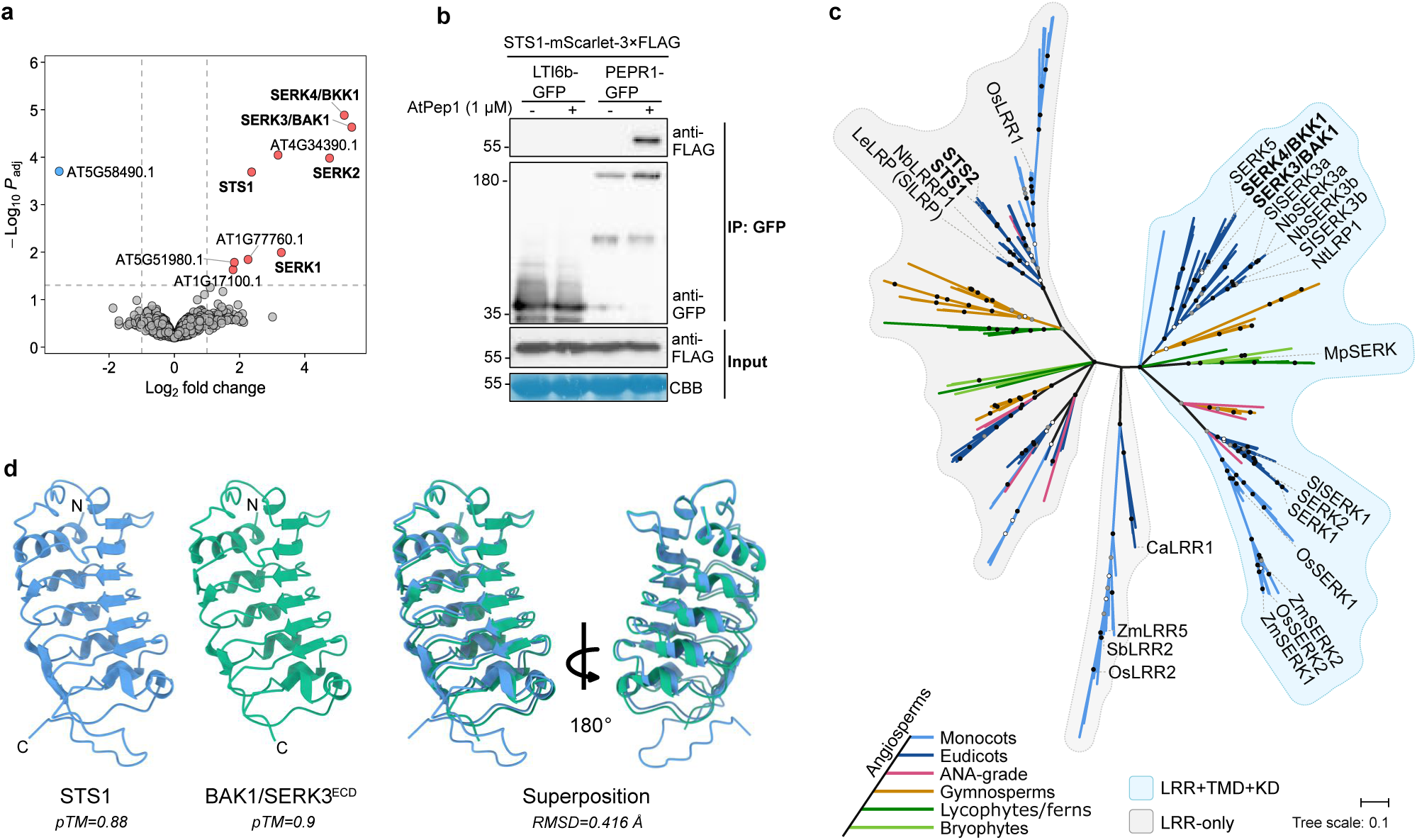
STS1 associates with the PEPR1 complex in response to AtPep1. **a**, Volcano plot showing changes in protein abundance associated with the PEPR1-GFP complex following treatment with 1 μM AtPep1 for 5 min relative to mock-treated samples. Each point represents a protein identified by affinity enrichment–mass spectrometry (AE-MS). Log_2_ fold change is shown on the x-axis and −log_10_(adjusted *P-*value) on the y-axis (*n* = 4 biological replicates). Proteins with adjusted *P* < 0.05 and |log_2_ fold change| > 1 were considered significant: red, enriched; blue, depleted. **b**, Co-immunoprecipitation of PEPR1-GFP or LTI6b-GFP from transiently transformed *Nicotiana benthamiana* leaves co-expressing STS1-mScarlet-3×FLAG. GFP-tagged proteins were immunoprecipitated using GFP-Trap beads after treatment with 1 μM AtPep1 or mock for 10 min. STS1-mScarlet-3×FLAG associated with PEPR1-GFP in an AtPep1-dependent manner, validating the interaction identified by AE-MS (**a**). **c**, Phylogenetic analysis of STS and SERK family proteins from representative land plant species (Supplementary Table 2). LRR domain sequences were aligned using MUSCLE, and an unrooted maximum-likelihood phylogenetic tree was constructed with 1,000 bootstrap replicates. Dots at nodes show bootstrap support (black, ≥95 %; grey, 80–94 %; open, 70–79 %); nodes with support below 70 % were collapsed. Proteins containing kinase domains are highlighted by a light gray background and proteins lacking both kinase and transmembrane domains are highlighted by light blue background. Branch colors denote major plant lineages: light green, bryophytes; dark green, lycophytes and ferns; light blue, monocots; and dark blue, dicots. **d**, Predicted structures of the STS1 (residues 28– 218) and BAK1/SERK3 (residues 26–200) ectodomains generated using AlphaFold 3^43^. Confidence metrics for both models are shown in Supplementary Fig. 4a. RMSD, 0.416 Å over 172 aligned Cα atoms (0.698 Å across all 175 pairs). Blots in **b** are representative of three independent experiments with similar results.

Among the ligand-induced interactors, we detected STS1 in all four biological replicates. The LRR domain of STS1 displays high sequence similarity to that of SERKs. STS1 carries a predicted signal peptide but lacks both a transmembrane region and an intracellular kinase domain^32^ (Extended Data Fig. 1a–c). Consistent with this architecture, STS1-mScarlet-3×FLAG transiently expressed in *Nicotiana benthamiana* accumulated in the apoplast, in the space between the plasma membranes of adjacent cells marked by the plasma membrane marker LTI6b-GFP^34^ (Extended Data Fig. 1d,e).

Enrichment of STS1 in PEPR1-GFP affinity purifications increased approximately fivefold following AtPep1 treatment relative to mock, indicating ligand-dependent association with PEPR1 (Fig. 1a). To validate independently the STS1–PEPR1 association, we performed co-IP assays following transient co-expression in *N. benthamiana*. PEPR1-GFP co-immunoprecipitated STS1-mScarlet-3×FLAG upon AtPep1 treatment, indicating that the two proteins associate *in planta* (Fig. 1b). In contrast, the plasma membrane marker LTI6b-GFP, used as a negative control, did not co-immunoprecipitate STS1-mScarlet-3×FLAG under the same conditions. Together with its similarity to SERK ectodomains, the ligand-dependent association of STS1 with PEPR1 raised the possibility that STS1 functions as a secreted extracellular modulator of RK complex assembly.

To test whether STS1 directly associates with PEPR1 in an AtPep1-dependent manner, we purified the recombinant Strep-tagged PEPR1 ectodomain (PEPR1^ECD^; residues 29–756) from *N. benthamiana* and His-tagged STS1 (residues 1–218) from HEK293 cells (Extended Data Fig. 2a). Both proteins eluted as single peaks corresponding to their monomeric molecular weights in size exclusion chromatography (SEC; Extended Data Fig. 2a). Purified PEPR1^ECD^ and STS1 were incubated in the presence or absence of AtPep1 and subjected to SEC, followed by immunoblotting of the elution fractions (Extended Data Fig. 2b). PEPR1^ECD^–AtPep1–STS1 complex formation was indicated by a peak shift in the SEC elution profile and co-elution of STS1 with PEPR1^ECD^ in the complex peak. In contrast, no PEPR1^ECD^–STS1 complex was detected in the absence of AtPep1. These data show that STS1 directly interacts with AtPep1-bound PEPR1^ECD^, consistent with the ligand-dependent enrichment of STS1 observed in AE-MS and co-IP experiments.

### STS proteins are evolutionarily conserved across land plants

STS proteins were previously identified as being phylogenetically related to SERKs^32^. We expanded this analysis by identifying STS homologs in representative land plant species including bryophytes, lycophytes, ferns, gymnosperms, early-diverging angiosperms (ANA-grade; *Amborella trichopoda* and *Nymphaea colorata*), monocots, and eudicots (Supplementary Table 2). Candidate family members were identified by BLASTp searches using Arabidopsis STS1 and SERK ectodomain protein sequences as queries (Extended Data Fig. 1 and Supplementary Table 2), yielding 226 STS1- and SERK-related sequences from 34 species across major land plant lineages. Phylogenetic analysis of the aligned ectodomains resolved three clades: the SERKs (101 sequences), a core STS clade containing *Arabidopsis* STS1 and STS2 (111 sequences), and a smaller STS-like clade (14 sequences) (Fig. 1c; Supplementary Fig. 2). All three clades were strongly supported in maximum-likelihood analyses (ultrafast bootstrap support of 99 %, 98 % and 100 %, respectively) (Supplementary Fig. 2 and Fig. 3), consistent with the broader LRR-RK phylogeny reported previously^32^ and supporting the designation SISTER TO SERK. Members of both the STS and SERK clades were present in every species examined, including bryophytes and lycophytes, indicating that the duplication giving rise to the STS clade predates the divergence of bryophytes from vascular plants. All members of the core STS clade retained the architecture of STS1: a predicted N-terminal signal peptide and an LRR ectodomain resembling that of the SERKs, without transmembrane or kinase domains (Extended Data Fig. 1 and Supplementary Table 2). Several previously described secreted LRR proteins fell within the core STS clade, including LeLRP (SlLRP) from tomato (*Solanum lycopersicum*, previously *Lycopersicon esculentum*)^35^, OsLRR1 from rice (*Oryza sativa*)^36^ and *N. benthamiana* NbLRRP1^37^. NbLRRP1 was recently reported to bind the NbBAK1 ectodomain and interfere with immune receptor complex assembly^37^. The placement of these proteins within the same clade indicates that these independently characterized proteins are members of a single ancient family.

The STS-like clade comprised 14 sequences from five grass species and from poplar, tomato and pepper. These include SbLRR2 from sorghum (*Sorghum bicolor*)^38^, OsLRR2 from rice^39^, CaLRR1 from pepper (*Capsicum annuum*)^40^ and ZmLRR5 from maize (*Zea mays*)^41^, which were previously described as SERK-related proteins lacking transmembrane and kinase domains and genetically linked to immunity. Unlike the core STS clade, which is present in all land plant lineages, the STS-like clade was found only in some flowering plants alongside core STS proteins. STS-like proteins also share a C-terminal motif that is absent from core STS proteins and SERKs (Supplementary Table 2). Our analysis also indicates that NtLRP1 (Nta01g18670.1), originally described as a truncated SERK-related protein lacking a kinase domain^42^, corresponds to a *Nicotiana* SERK ortholog. NtLRP1 is therefore not a member of the STS family; the sequence reported in that study seems to be an incomplete transcript, and the corresponding locus in the *N. tabacum* genome encodes a full-length RK with transmembrane and cytoplasmic kinase domains (Fig. 1c and Supplementary Table 2).

### STS1 engages PEPR1 through the SERK co-receptor binding interface

To investigate the structural basis of STS1 function, we generated AlphaFold 3 (AF3)-based predictions^43^ of the STS1 and SERK3/BAK1 ectodomains and superposed them. Structural alignment revealed near-identical LRR domain architectures, with a root-mean-square deviation (RMSD) of 0.416 Å over 172 aligned C_α_ atoms between STS1 and BAK1 ectodomains, indicating that the two proteins share a conserved LRR fold despite the absence of transmembrane and kinase domains in STS1 (Fig. 1d). Structural similarity alone does not indicate function, as SERK-like ectodomain folds also occur in LRR-RKs with distinct roles^44^. To test whether this similarity extends to the receptor-binding surface, we examined the 12 BAK1 residues that contact LRR-RKs or their ligands in solved SERK ectodomain complex structures^3,13,14,33,45^. STS1 retains 11 of them, including those corresponding to L53, F60 and F144, whose mutation disrupts ligand-induced receptor binding^33,45^ (Fig. 2a). In contrast, the subfamily-II LRR-RKs NSP-INTERACTING KINASE 1 (NIK1) and CLAVATA3 INSENSITIVE RECEPTOR KINASE 2/CLE-RESISTANT RECEPTOR KINASE (CIK2/CLERK) each retain only three of these residues (Fig. 2a). We next generated AF3 predictions of the PEPR1^ECD^– AtPep1–STS1 complex and compared the predicted interface with the modeled PEPR1^ECD^– AtPep1–BAK1^ECD^ interface (Fig. 2b; Extended Data Fig 3a). STS1 was predicted to contact PEPR1 through surfaces corresponding to the previously reported SERK receptor-binding regions, with interface residues conserved between STS1 and BAK1^33^.

**Fig. 2.**
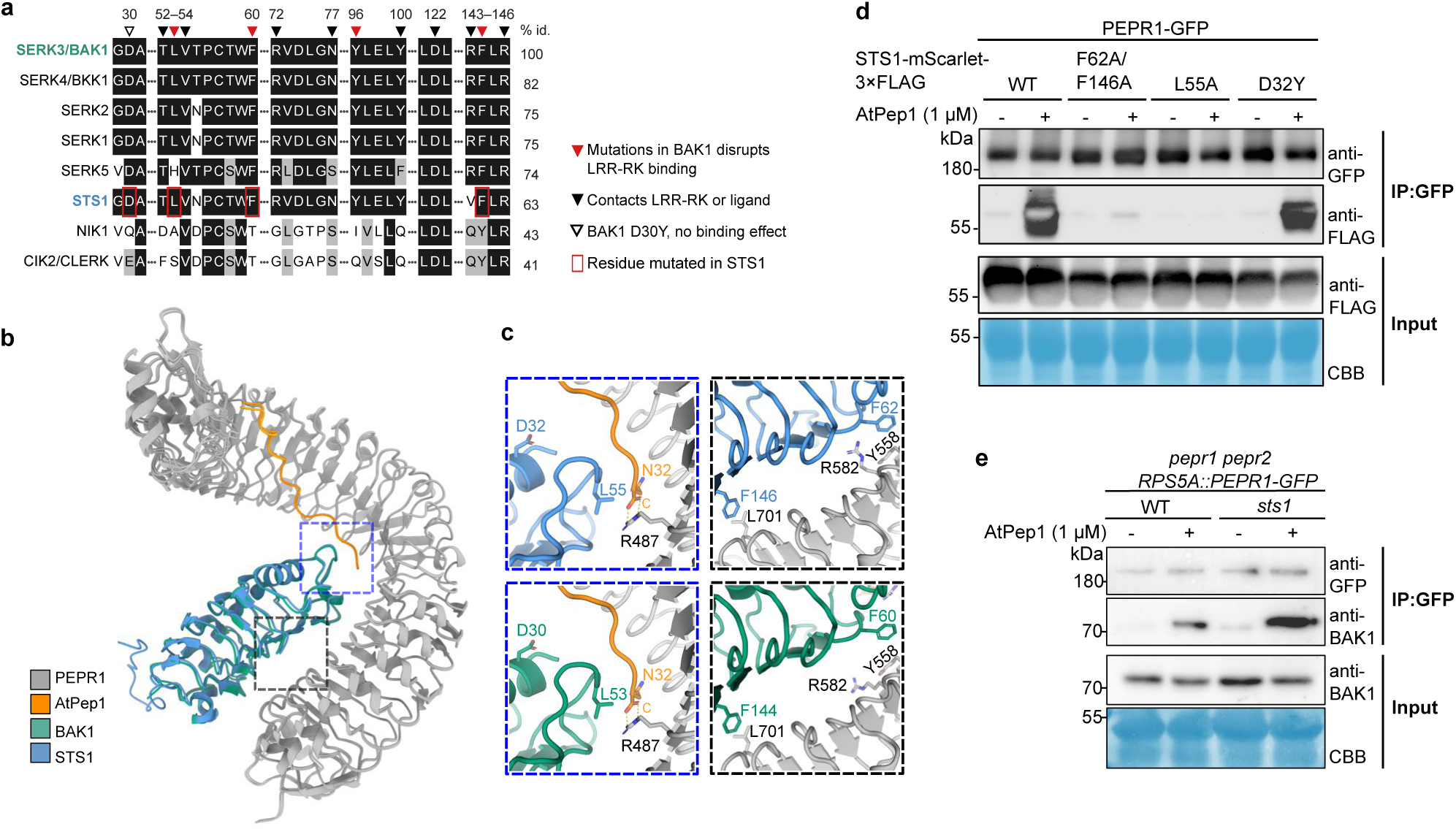
STS1 structurally resembles SERK ectodomain and inhibits PEPR1–BAK1 complex formation. **a**, Segments of an ectodomain alignment of SERK1–5, STS1, NIK1 and CIK2/CLERK, showing BAK1 receptor-interface residues. Dots separate non-contiguous segments and numbers indicate BAK1 residue positions. Residues identical to BAK1 are shaded black and similar residues grey. Triangles mark BAK1 residues whose mutation disrupts ligand-induced binding to FLS2^45^ and PEPR1^33^ (red), residues that contact LRR-RKs or their ligands in SERK complex structures^3,13,14,33,45^ (black), and D30, whose substitution D30Y does not affect FLS2–BAK1 association^45^ (white). Red boxes indicate the STS1 residues mutated in **d**. % id., identity to BAK1 across the ectodomain (BAK1^ECD^; residues 26–200). **b**, AlphaFold 3-predicted structural models of the STS1–AtPep1–PEPR1^ECD^ and BAK1^ECD^–AtPep1–PEPR1^ECD^ complexes showing similarity between their interaction interfaces. **c**, Structural comparison of the STS1–PEPR1 and BAK1–PEPR1 interaction interfaces. Insets highlight STS1 L55, F62 and F146, corresponding to BAK1 L53, F60 and F144, whose mutation disrupts PEPR1 binding^33^. **d**, Co-immunoprecipitation of wild-type STS1-mScarlet-3×FLAG or the variants D32Y, L55A and F62A/F146A (corresponding to BAK1 D30, L53 and F60/F144; see **a**,**c**) with PEPR1-GFP, transiently co-expressed in *N. benthamiana* leaves. PEPR1-GFP was immunoprecipitated using GFP-Trap beads after treatment with 1 μM AtPep1 or mock for 10 min. **e**, Co-immunoprecipitation of BAK1 with PEPR1-GFP in 12-day-old *pepr1 pepr2/RPS5a::PEPR1-GFP* seedlings in a wild-type STS1 or *sts1* background. Immunoprecipitation and treatments were as in **d**; BAK1 was detected with an anti-BAK1 antibody. Blots in **d** and **e** are representative of three independent experiments with similar results.

**Fig. 3.**
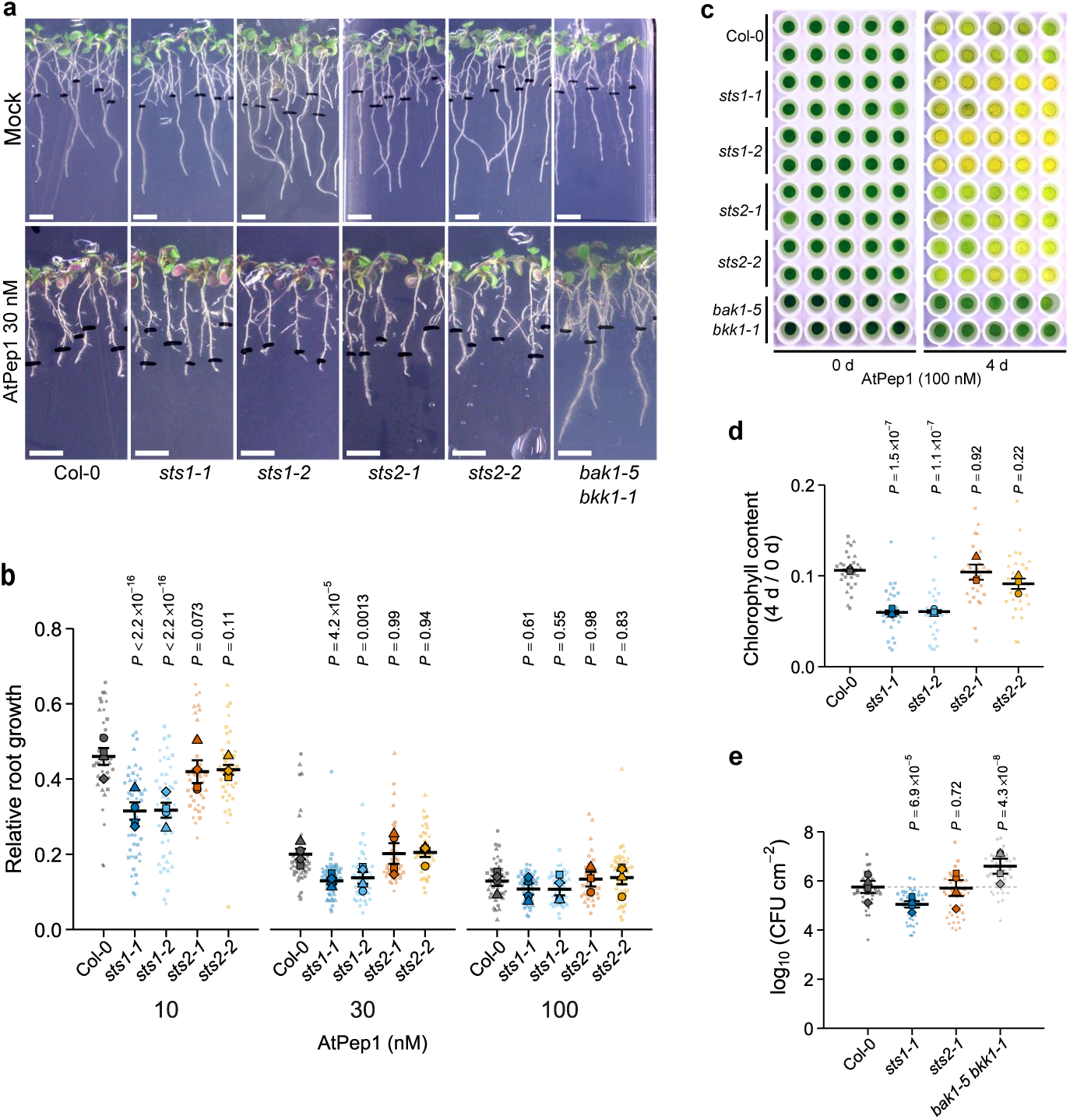
STS1 negatively regulates AtPep1–PEPR1 responses. **a**, Representative images of root growth inhibition by 30 nM AtPep1. Seedlings of wild-type (Col-0), *sts* mutants (*sts1-1*, *sts1-2*, *sts2-1* and *sts2-2)* and *bak1-5 bkk1-1* were grown for 5 d on half-strength Murashige and Skoog (½ MS) agar plates and transferred to ½ MS agar plates supplemented with 30 nM AtPep1 or mock for a further 4 d. Scale bars, 50 mm. **b**, Primary root growth of seedlings grown as in **a** on 10, 30 or 100 nM AtPep1, relative to the mean of the same genotype on mock in the same experiment. Small dots, individual roots (*n* = 9–24 per genotype and concentration per experiment); large symbols, experiment means, with symbol shape indicating the experiment; horizontal lines and error bars, mean ± s.e.m. of three independent experiments. **c**, AtPep1-induced senescence of leaf discs from 4-week-old plants treated with 100 nM AtPep1 or mock and incubated for 4 d in the dark. Senescence was assessed by chlorophyll loss and leaf yellowing. **d**, Chlorophyll content of AtPep1-treated leaf discs at day 4 relative to each genotype’s mean chlorophyll content at day 0. Each point represents one sample of six pooled leaf discs (*n* = 7–14 per genotype, from three independent experiments). **e**, Bacterial titers of *Pseudomonas syringae* pv. tomato DC3000 (*Pst* DC3000) in 4-week-old plants, determined 3 d after syringe infiltration (OD_600_ = 0.0002). *n* = 34-42 (at least six replicates from each of four independent experiments, indicated by point shape). The dashed line marks the mock level. In **d** and **e**, superplots show the median and interquartile range, with whiskers extending to 1.5× the interquartile range. In **b**, **d** and **e**, numbers above each genotype are *P* values for comparison with Col-0 (**b**, within each concentration, two-way ANOVA with experiment as a blocking factor; **d**,**e**, one-way ANOVA; all followed by Dunnett’s test). Images in **a** and **c** are representative of three independent experiments with similar results.

To test this model experimentally, we introduced point mutations at predicted receptor-binding residues of STS1, guided by the PEPR1 structure^33^ and our AF3 prediction of the PEPR1– STS1 complex. We generated the single substitution L55A and the double substitution F62A/F146A, corresponding to BAK1 L53 and F60/F144, respectively. As a negative control, we generated D32Y, corresponding to BAK1 D30, which lies outside the receptor-binding surface in the FLS2^ECD^–flg22–BAK1^ECD^ structure^45^, STS1 D32 likewise lies outside the predicted interface in our model (Fig. 2c; Extended Data Fig. 3a). Co-IP assays in *N. benthamiana* showed that L55A abolished the association of STS1 with PEPR1 and F62A/F146A reduced it, whereas D32Y had no detectable effect (Fig. 2d). STS1 L55A accumulated to levels comparable to those of the wild-type protein in the co-IP inputs and retained apoplastic localization when transiently expressed in *N. benthamiana* (Fig. 2d and Extended Data Fig. 3b), indicating that the loss of binding is not due to instability or mis-localization. Thus, STS1–PEPR1 association depends on residues conserved from the BAK1 receptor-binding interface, supporting the AF3 model in which STS1 engages PEPR1 through the surface predicted to be occupied by BAK1^33^.

### STS1 competes with BAK1 for association with PEPR1

Because STS1 binds PEPR1 via the interface normally occupied by the SERK co-receptors, yet lacks the intracellular kinase domain required for downstream signaling, we reasoned that its binding would occlude the co-receptor interface and thereby block BAK1 recruitment. We therefore asked whether STS1 influences AtPep1-induced BAK1 association with PEPR1 *in planta*. We performed co-IP assays using PEPR1-GFP as bait in *pepr1 pepr2/RPS5a::PEPR1-GFP* seedlings^23^ following AtPep1 treatment. Introducing the CRISPR-Cas9-generated *sts1* loss-of-function mutation (Extended Data Fig. 4) into this background increased AtPep1-induced BAK1 association with PEPR1 relative to the line carrying wild-type *STS1* (Fig. 2e). Conversely, in *N. benthamiana* leaves co-expressing PEPR1-GFP and NbBAK1/NbSERK3b (Nbe13g26960.1)-4×HA, co-infiltration of *Agrobacterium* carrying *35S::STS1-mScarlet-3×FLAG* at increasing densities (OD_600_=0, 0.05 or 0.1) reduced AtPep1-induced NbBAK1 recruitment to PEPR1 in a dose-dependent manner (Extended Data Fig. 3c). Together with the overlapping interface, these results support a model in which STS1 competes with BAK1 for a shared interface on the PEPR1 ectodomain, limiting AtPep1-induced co-receptor recruitment and thereby receptor complex activation.

### STS1 negatively regulates AtPep1-induced responses

To determine the functional consequences of STS1-mediated interference with PEPR1–BAK1 complex formation, we generated two independent CRISPR-Cas9 mutant alleles each of *STS1* (*sts1-1* and *sts1-2*) and *STS2* (*sts2-1* and *sts2-2*) (Extended Data Fig. 4a). *sts1-1* and *sts2-1* plants did not show detectable shoot growth phenotypes under our controlled growing conditions (Extended Data Fig. 4b). AtPep1 is known to inhibit primary root growth^23,25^. We therefore assessed root growth responses following peptide treatment. Both *sts1* mutants exhibited enhanced root growth inhibition in response to AtPep1 treatment compared with wild-type Col-0, whereas *sts2* mutants responded as wild-type (Fig. 3a,b). The *bak1-5 bkk1-1* mutant, included as a control for impaired PEPR signaling^10^, exhibited only weak sensitivity to AtPep1 (Fig. 3a). The hypersensitivity of *sts1* was most pronounced at low AtPep1 concentrations (10 and 30 nM) and diminished at the saturating concentration (100 nM) (Fig. 3b; see also Supplementary Fig. 5 for 50 nM). This dose-dependence is consistent with STS1 limiting PEPR1–BAK1 complex formation: when AtPep1 is limiting, loss of STS1 enhances the response, whereas at saturating AtPep1 the response approaches its maximum in both genotypes. We next examined AtPep1-induced leaf senescence, another output of PEPR signaling^24^. Consistent with the root growth inhibition assay, AtPep1 treatment caused a greater reduction in chlorophyll content in *sts1* mutants than in wild-type Col-0, indicating enhanced senescence (Fig. 3c,d). In contrast, *sts2* mutants exhibited responses comparable to wild-type (Fig. 3c,d). Given the central role of AtPep1–PEPR signaling in damage-associated molecular pattern (DAMP)-triggered immunity^46–49^, we asked whether the enhanced AtPep1 responsiveness of *sts1* affects bacterial susceptibility. Following leaf syringe-infiltration with *Pseudomonas syringae* pv. tomato (*Pst*) DC3000, *sts1-1* accumulated fewer bacteria than wild-type Col-0 plants, whereas *sts2-1* was indistinguishable from the wild type. The *bak1-5 bkk1-1* mutant, included as a hyper-susceptible control, accumulated more bacteria (Fig. 3e).

Previously published RNA-seq data^50^ showed that *STS1* transcript levels increase following AtPep1 treatment similar to *BAK1*, whereas *STS2* did not (Extended Data Fig. 5a). Consistent with this, *STS1pro::GUS* activity was barely detectable without treatment, but increased after AtPep1 treatment in both shoots and roots (Extended Data Fig. 5b), suggesting transcriptional feedback regulation.

Together, these results show that loss of STS1 enhances PEPR-mediated responses, consistent with its role in limiting PEPR1–BAK1 complex formation.

### STS1 directly binds ligand-bound LRR-RK ectodomains

We next assessed whether STS1 physically interacts with different LRR-RKs. To this end, we first expressed and purified the isolated ectodomains of STS1, SGN3, FLS2 and PEPR1 (Fig. 4a,b) and quantified their interactions with STS1 by grating-coupled interferometry (GCI) (Fig. 4c). In the absence of its ligand CIF2, STS1 bound SGN3^ECD^ with low affinity (*K_d_* ∼ 30 μM) (Fig. 4d). Adding saturating concentrations of the CIF2^26,27^ strongly enhanced STS1 binding (∼40-fold increase; *K_d_* _=_ 800 nM), indicating that STS1 binds SGN3 in a ligand-dependent manner (Fig. 4d). Binding of STS1 to FLS2^ECD^ and PEPR1^ECD^ was not detectable in the absence of ligand and reached *K_d_* values of approximately 5 μM in the presence of flg22 and AtPep1, respectively (Fig. 4d). STS1 also bound the BRI1 ectodomain in a ligand-dependent manner, with *K_d_* values of 2 μM and 260 nM in the absence and presence of brassinolide, respectively (Extended Data Fig. 6).

**Fig. 4.**
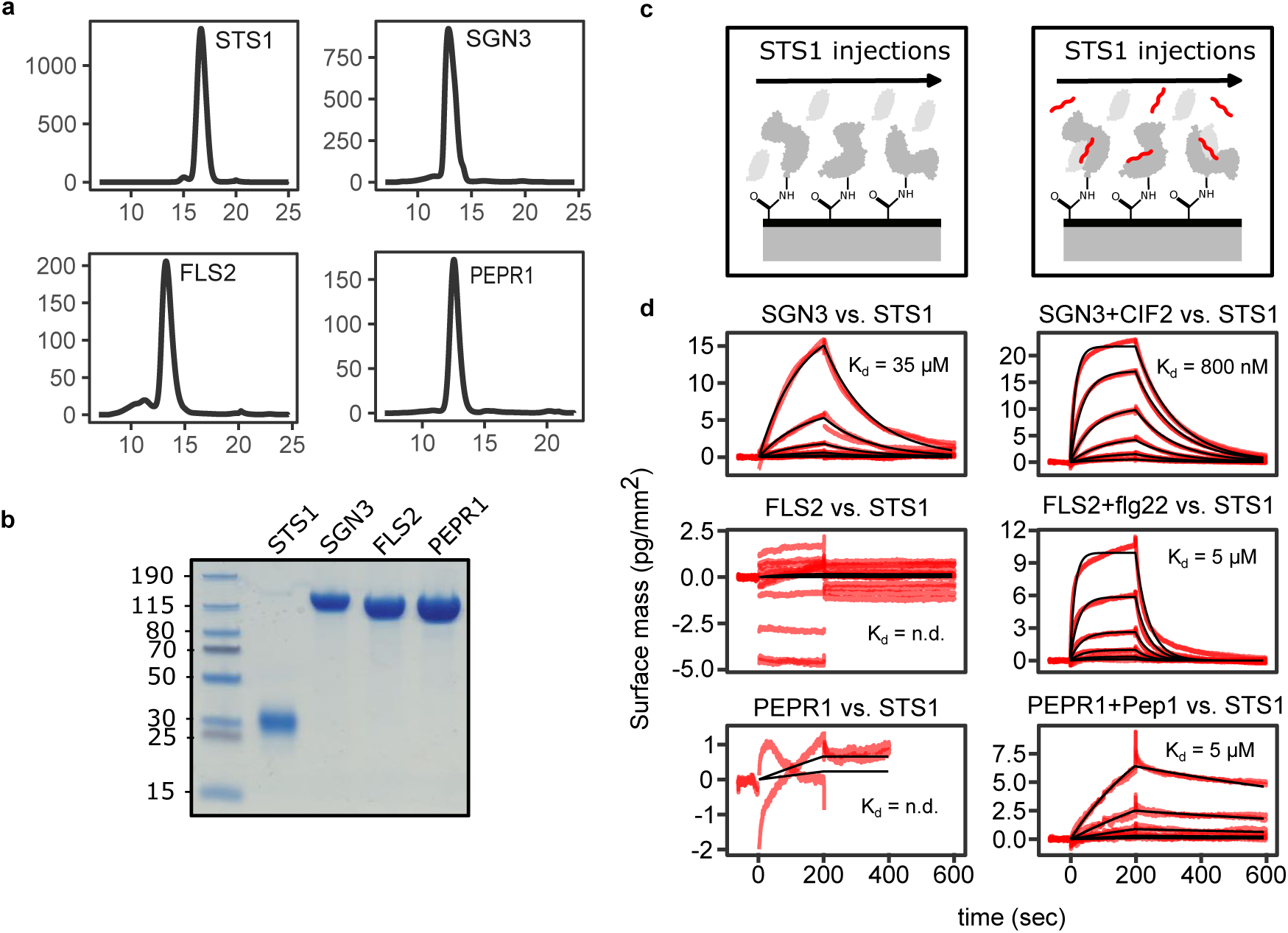
STS1 interacts with the ectodomains of multiple LRR-RKs in the presence of their cognate peptide. **a**, Size-exclusion chromatography profiles of the secreted protein STS1 (residues 27-218) and the purified ectodomains of FLS2 (residues 1-800), SGN3 (19-870) and PEPR1 (1-767). absorbance at 280 nm (mAU) is plotted against elution volume (ml). **b,** SDS-PAGE analysis of the purified proteins used in this study. **c,** Schematic overview of the STS1 binding assays. The immobilized receptor ectodomain is shown in dark gray, the injected STS1 ectodomain ligand in light gray, and the respective peptide ligand in red. **d**, Grating-coupled interferometry (GCI) binding kinetics for amine-coupled SGN3, FLS2 and PEPR1 ectodomains versus STS1, assayed either in the absence or presence of a high, saturating concentration of the respective peptide ligand (100 nM CIF2, 15 μM flg22, or 2 μM Pep1). Sensorgrams are shown with red traces representing the experimental data and black lines representing the global fits (*n* = 2). The corresponding dissociation constants (*K_d_*) are shown alongside.

We next asked how these *in vitro* binding data relate to the association of STS1 with receptors in planta. STS1-mScarlet-3×FLAG co-expressed in *N. benthamiana* was enriched with PEPR1-GFP but not with FLS2-GFP, EFR-GFP or MIK2-GFP following treatment with their respective ligands (Extended Data Fig. 7a), and transient expression of STS1-3×FLAG, STS2-3×FLAG or NbLRRP1-3×FLAG did not reduce flg22-induced ROS production relative to the control (LTI6b-GFP), although all three proteins accumulated to detectable levels (Extended Data Fig. 7b,c). This data suggest that the association of STS1 with different RKs *in planta* is influenced by other parameters than the ones measured in in vitro binding assays with purified ectodomains in solution.

Our binding assays nevertheless revealed that STS1 directly binds ligand-bound LRR-RK ectodomains with mid-nanomolar to low-micromolar affinity. This is reminiscent of the LRR ectodomains of SERKs, which bind SGN3, FLS2, PEPR1 and other LRR-RKs in a ligand-dependent manner with comparable affinity^3,28,33,51^. The dissociation constants of the STS1–SGN3^ECD^, STS1–FLS2^ECD^, STS1–PEPR1^ECD^ and STS1–BRI1^ECD^ complexes suggest that STS1 could compete with SERKs for receptor binding. Of the peptide receptors tested, STS1 bound SGN3^ECD^ with the highest affinity. We therefore asked whether STS1 regulates CIF–SGN3 signaling.

### STS1 attenuates CIF–SGN3 signaling in the root endodermis

SGN3 acts in a developmental context, perceiving CIF peptides in the root endodermis to direct lignin deposition at the Casparian strip^26,28,52^. Using an *STS1pro::3xmCherry-NLS* transcriptional reporter line, we observed that *STS1* is predominantly expressed in the root endodermis, the cell layer in which the Casparian strip forms (Fig. 5a and Extended Data Fig. 8a,b). STS1 is therefore expressed in the cell layer where SGN3 perceives CIF peptides. We next examined whether STS1 affects SGN3-dependent phenotypes in the endodermis. Whereas wild-type Col-0 deposited lignin only at the Casparian strip, *sts1-1* and *sts1-2* accumulated ectopic lignin at endodermal cell corners, characteristic of enhanced SGN3 signaling, while *sts2-1* and *sts2-2* were indistinguishable from wild type (Fig. 5b,c). This ectopic lignification was not accompanied by a defect in Casparian strip formation itself: in lines carrying *CASP1pro::CASP1-GFP*, the CASP domain became continuous after the same number of endodermal cells in *sts1-1*, *sts2-1*, and wild-type Col-0, and the mature strip showed no increase in discontinuity (Extended Data Fig. 8c–e). PI penetration was also blocked at a comparable endodermal cell position in all three genotypes, indicating an intact apoplastic barrier (Extended Data Fig. 8f). The ectopic lignin in *sts1* mutants therefore most likely does not arise from delayed or discontinuous Casparian strip formation, but instead from enhanced or extended CIF responsiveness.

**Fig. 5.**
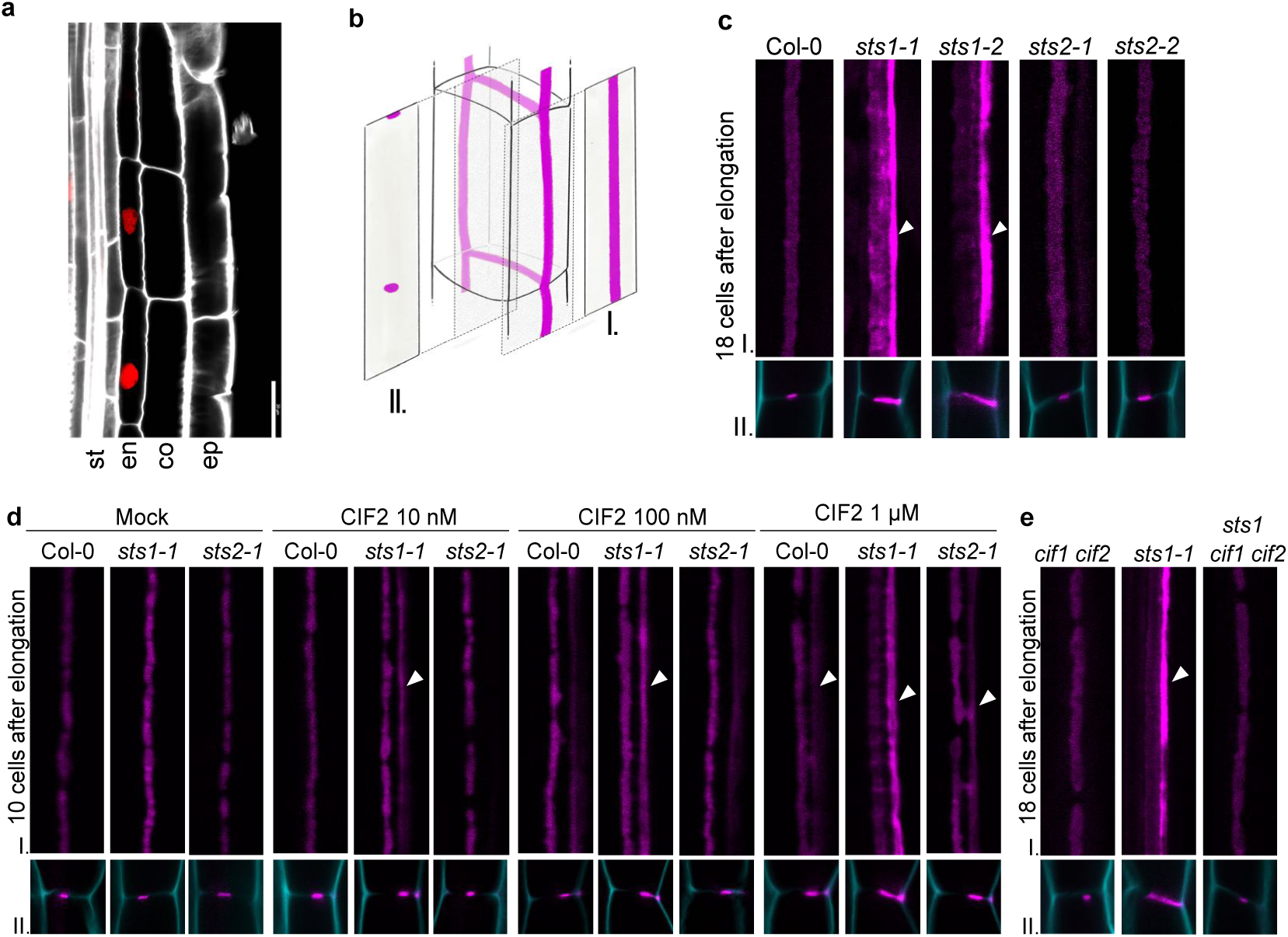
STS1 negatively regulates CIF2–SGN3 signaling. **a**, Root expression pattern of *STS1* revealed by *STS1pro:: 3×mCherry-NLS*. Fluorescence is detected in the endodermis. epi, epidermis; co, cortex; end, endodermis; st, stele. Scale bar, 20 μm. **b**, Lignin accumulation patterns at the endodermal surface (I) and in median optical sections (II). Schematics indicate the position of the corresponding optical sections within a three-dimensional representation of an endodermal cell. **c,** Lignin deposition in Col-0, *sts1* and *sts2* mutants at the mature Casparian strip stage (18^th^ endodermal cell after the onset of elongation). **d**, Lignin deposition phenotypes in *sts1-1* and *sts2-1* visualized at the endodermal surface and in median optical sections at the differentiating Casparian strip stage (10^th^ endodermal cell after the onset of elongation) after treatment with CIF2 at 10 nM, 100 nM, or 1 μM for 3 h. Arrowheads indicate ectopic lignin deposition on the cortex-facing side. **e**, Lignin deposition in *sts1-1, cif1 cif2* and *cif1 cif2 sts1* at the mature Casparian strip stage. In **c–e**, 5-day-old seedlings were imaged at the endodermal surface and in median optical sections; lignin and cell walls were stained with Basic Fuchsin (magenta) and Calcofluor White (cyan), respectively; arrowheads indicate ectopic lignin deposition on the cortex-facing side. Images in a and c–e are representative of at least three independent experiments with similar results.

To test this, we applied CIF2 peptide exogenously. In a dose–response assay, *sts1-1* was hypersensitive to CIF2, showing ectopic lignification already at 10 nM and 100 nM, concentrations at which Col-0 and *sts2-1* showed no response. At 1 μM, *sts1-1* ectopic lignification was more pronounced than in Col-0 and *sts2-1,* consistent with STS1 dampening sensitivity to CIF2 (Fig. 5d). To determine whether the ectopic lignin in *sts1* was driven by endogenous CIF signaling, we generated a *cif1 cif2 sts1* triple mutant. Loss of both CIF peptides abolished the ectopic lignification of *sts1*, which then phenocopied *cif1 cif2* (Fig. 5e). Together, these results indicate that STS1 raises the threshold for SGN3 activation by endogenous CIF peptides. Its loss sensitizes the endodermis to CIF perception and causes ectopic lignification without affecting Casparian strip formation. STS1 therefore acts as an extracellular regulator of at least two endogenous peptide-perceiving LRR-RKs, PEPR1 in the context of AtPep1-induced immunity and SGN3 in the context of CIF-induced endodermal development.

## Discussion

The regulation of RK signaling amplitude and duration is critical for appropriate immune and developmental responses. Insufficient signaling leaves plants susceptible to pathogens, while excessive or prolonged activation can cause growth penalties and tissue damage. Plants must therefore calibrate this trade-off, and the components that do so act at several levels of the pathway^53,54^. Our work identifies STS1 as a secreted SERK-like protein that acts at the first step of signal transduction, attenuating receptor complex assembly and limiting signaling outputs of peptide receptors that regulate both immunity and development.

We propose that STS1 acts as a soluble secreted competitor for SERK co-receptor recruitment. STS1 binds AtPep1-bound PEPR1 directly. Residue conservation, AF3 modeling and interface mutagenesis indicate that it does so through surfaces overlapping the predicted SERK-binding interface (Fig. 2). Because STS1 lacks the intracellular kinase domain required for complex activation, its association would block SERK recruitment and thereby downstream signaling. BAK1 recruitment to PEPR1 was reduced by STS1 in a dose-dependent manner in *N. benthamiana* and was increased in *sts1* mutants, which also showed enhanced AtPep1-induced responses, consistent with STS1 and BAK1 competing for the same surface on PEPR1. *STS1* is itself induced by AtPep1 (Extended Data Fig. 5), suggesting that it acts on PEPR signaling as part of a negative feedback loop. Whether this loop shapes the duration of AtPep1 responses, rather than only their amplitude, remains to be tested^53^.

STS1 binding to PEPR1 is ligand-dependent, as is SERK recruitment to LRR-RK ectodomains. STS1 was enriched with AtPep1-bound PEPR1 in AE-MS and co-IP assays, no stable complex with the unliganded receptor was detected by SEC, and AtPep1 enhanced binding in GCI assays (Fig. 4). The residues STS1 uses are the same as those used by the co-receptor to interact with the ligand-occupied receptor: L55, which is required for association with PEPR1 and F62/F146, which contribute to it (Fig. 2), corresponds to BAK1 L53 and F60/F144, respectively. L53 stabilizes the loop contacting the AtPep1 C-terminus in the modeled PEPR1^ECD^ –AtPep1–BAK1^ECD^ complex and is required for AtPep1-induced PEPR1^ECD^ –BAK1^ECD^ association *in vitro*^33^, and F60 and F144 are required for ligand-induced BAK1 association with several LRR-RKs, including PEPR1 and FLS2^33,45^. Inhibition is therefore conditional on ligand perception, and its effect is greatest where ligand is limiting, as seen in the *sts1* dose response to AtPep1 (Fig. 3b). This distinguishes STS1 from decoy receptors, which limit some mammalian signaling pathways by intercepting the ligand before it reaches a functional receptor^55^. STS1 does not prevent perception; instead, it binds the receptor after ligand binding and limits subsequent assembly of the receptor–co-receptor complex. Whether STS1 intercepts the ligand-bound receptor before the SERKs engage or exchanges with them once complexes have assembled cannot be resolved by our data.

SERKs act as co-receptors for many LRR-RKs across immunity and development. Inhibition imposed on the co-receptor is therefore in principle shared by every pathway that recruits it, whereas inhibition imposed on a receptor ectodomain is confined to the pathway that receptor serves. Most known regulators of SERK–receptor complex formation are membrane-anchored, and many act from the co-receptor side. For example, the LRR pseudokinases BAK1-INTERACTING RECEPTOR-LIKE KINASE 2 (BIR2) and BIR3 bind the BAK1 ectodomains and restrict its availability in the resting state, and are released upon ligand perception^56–58^. NSP-INTERACTING KINASE 1 (NIK1), a subfamily-II LRR-RK related to SERKs, also limits FLS2–BAK1 complex formation, but its association with both proteins is enhanced by BAK1-dependent phosphorylation of its kinase domain, and it is retained rather than released once flg22 is perceived^59,60^. In Pep signalling, however, NIK1 and its paralogues act as positive regulators; they are not required for PEPR–SERK association but are needed for full phosphorylation output from the receptor complex and for activation of the immune kinase BOTRYTIS INDUCED KINASE 1 (BIK1)^61^. The malectin-like RK FERONIA (FER) and the associated GPI-anchored LORELEI-LIKE GPI-ANCHORED PROTEIN 1 (LLG1) scaffold FLS2–BAK1 complexes and mediates their inhibition upon perception of RAPID ALKALINIZATION FACTOR 23 (RALF23)^62,63^. The FER-related RK ANXUR1 associates constitutively with FLS2 and BAK1, and flg22 perception promotes its association with BAK1, reducing FLS2–BAK1 complex formation^64^. The subfamily-I LRR-RK IMPAIRED OOMYCETE SUSCEPTIBILITY 1 (IOS1) associates with FLS2, EFR and BAK1 and contributes to ligand-induced complex formation^65^. Further control is imposed after activation and from the cytoplasmic side, by E3 ubiquitin ligases and phosphatases^29,53,66^. STS1 differs from all of these in being secreted and soluble rather than membrane-anchored, and from most in engaging the ligand-binding receptor rather than the co-receptor. A conceptually inverse strategy has been reported for ZtLRR, a secreted effector of *Zymoseptoria tritici* that consists of a single LRR domain predicted to resemble plant LRR-RK ectodomains, associates with TaBAK1 and suppresses immunity in *N. benthamiana* and wheat^67^. ZtLRR thus resembles a receptor ectodomain and binds the co-receptor, whereas STS1 resembles a co-receptor ectodomain and binds the receptor. Receptor–co-receptor assembly is therefore a critical step that can be regulated by membrane-anchored regulators and by secreted apoplastic LRR proteins.

Related activities to STS1 have been described for other secreted LRR-only proteins, but the reported targets are different. NbLRRP1 in *N. benthamiana* resembles the NbBAK1 ectodomain, interferes with NbBAK1-containing immune complexes, and attenuates flg22-induced responses when overexpressed^37^. Similarly, OsLRR2 in rice was reported to bind OsSERK1 and OsSERK2 and to reduce their association with OsPEPR1, OsFLS2 and OsBRI1^39^, whereas ZmLRR5 in maize binds the ectodomain of the wall-associated kinase ZmWAK17^41^. Their independent identification in distantly related species, together with the presence of STS proteins in bryophytes and lycophytes, indicates that regulation of RK complexes by secreted LRR-only proteins is an ancient and widespread regulatory mechanism. NbLRRP1 falls within the core STS clade in our phylogeny, and OsLRR2 and ZmLRR5 within the STS-like clade (Fig. 1c). The reported targets therefore do not follow the phylogeny: members of the same clade have been placed at different nodes, and clade membership therefore does not predict the mode of action, which must be established experimentally. Our data place STS1 as acting directly on the receptor. STS1 bound PEPR1, SGN3, FLS2 and BRI1 ectodomains directly in a ligand-dependent manner (Fig. 4 and Extended Data Fig. 6). Notably, in our hands, transient expression of NbLRRP1, STS1 or STS2 did not reduce flg22-induced ROS production relative to the control, despite detectable accumulation of all three proteins (Extended Data Fig. 7b,c). Consistently, although STS1 binding to SERK ectodomains was not tested directly, AF3 predictions had much lower scores than other RK ECDs, including in the presence of flg22 (Extended Data Fig. 9). A protein that resembles a SERK ectodomain would be expected to engage a receptor, as SERKs do; ZmLRR5, which binds ZmWAK17 directly^41^, fits this expectation. Whether the difference from the reported activity of NbLRRP1 reflects genuine divergence between these proteins or differences in assay timing and conditions remains to be established.

The association of STS1 with SGN3 extends this mechanism beyond immunity. SGN3 and PEPR1 both belong to the subfamily XI of LRR-RKs, are peptide-activated, and depend on SERK co-receptors^28,29^. STS1 bound SGN3 in a CIF-dependent manner, loss of STS1 sensitized the endodermis to applied and endogenous CIF, and the ectopic lignification of *sts1* was suppressed in the *cif1 cif2 sts1* triple mutant, placing STS1 in the CIF–SGN3 pathway. That STS1 limits signaling in both immunity and development indicates that the mechanism is not specific to a single pathway.

STS1 was recovered with PEPR1 *in planta* but not with FLS2, EFR or MIK2, although it bound all three ectodomains *in vitro*. Competition between STS1 and SERKs is unlikely to be the same for every receptor: SERK ectodomains bind their ligand-bound receptors with dissociation constants spanning orders of magnitude^28,51,68^, and the abundance of receptor, co-receptor and STS varies with tissue and treatment. PEPR1 ectodomain was among the weakest binders in our *in vitro* assays, yet PEPR1-STS1 association was the clearest *in planta*. Consistent with a competitive mechanism at PEPR1, the enhanced AtPep1 responsiveness of *sts1* was most pronounced at limiting ligand concentrations (Fig. 3a,b). Both the competition observed at PEPR1 and the absence of an effect at FLS2, EFR and MIK2 were measured in *N. benthamiana*, which expresses its own SERK co-receptors and at least one STS-clade protein, NbLRRP1 (Fig. 1c)^37^; endogenous proteins of both classes are present in these assays and could influence the outcome. AF3 predicted interfaces between STS1 and several further LRR-RK ectodomains, including PHLOEM INTERCALATED WITH XYLEM/TDIF RECEPTOR (PXY/TDR), HAESA-LIKE 3 (HSL3), RGF1 INSENSITIVE 1/ROOT MERISTEM GROWTH FACTOR RECEPTOR 1 (RGI1/RGFR1) and PHYTOSULFOKINE RECEPTOR 1 (PSKR1) (Extended Data Fig. 9)^29,30^. We also found that STS1 can bind BRI1^ECD^ with high affinity, suggesting that STS1’s function might be borader than the one described here for PEPR1- and SGN3-mediated signaling.

STS1 and STS2 were recently named AUXIN RESPONSE FACTOR 3 (ARF3)-INTERACTING PROTEIN 1 and 2 (AIP1 and AIP2), respectively, and suggested to act in the nucleus to regulate the expression of the transcription factor WUSCHEL-RELATED HOMEOBOX 5 (WOX5) and specify the root stem cell niche in response to auxin^69^. Given that STS1 is a secreted extracellular protein, its role as an ARF3-associated protein in mediating nuclear processes raises questions. An alternative explanation is that these root phenotypes reflect extracellular modulation of peptide–receptor signaling. Several subfamily-XI LRR-RKs, to which PEPRs and SGN3 belong, regulate root meristem activity, including CLAVATA1 (CLV1), which perceives CLE40 to restrict WOX5 expression and distal stem cell fate^70,71^, the RGI/RGFR receptors which perceive ROOT MERISTEM GROWTH FACTOR (RGF) peptides to maintain root meristem growth^72–74^, and BARELY ANY MERISTEM 3 (BAM3), which perceives CLE45 in the developing protophloem^75^. Whether STS1 also modulates co-receptor recruitment by these receptors will be an important question for future studies.

Our results show that STS1 is part of a conserved family of secreted LRR proteins and that it tunes the amplitude of peptide-mediated LRR-RK signaling by competing with SERKs for the co-receptor binding surface on the receptor. STS1 thus adds an extracellular layer to the control of receptor complex assembly, allowing signaling outputs to be tuned rather than simply switched on or off. Fuelled by our results, future research should address what is the broader role of STS proteins in diverse plant species and, more generally, of the many extracellular LRR proteins encoded by plant genomes in regulating cell-surface signaling.

## Data availability

Affinity enrichment proteomics raw data for PEPR1 following ligand treatment are available from ProteomeXchange with identifier PXD082594. All other data supporting the findings of this study are presented in the main text, figures and Supplementary Information. Source data are provided with this paper.

## Acknowledgments

We thank Elina Leu for help generating the *STS* constructs, Yoonyoung Lee for help with the infection assays, Jack Rhodes for proposing the initial hypothesis on STS function that led to this project, Keran Zhai, Yukihisa Goto, Henning Mühlenbeck and Chitthavalli Y. Harshith for valuable input and ideas, and Eugenia Russinova for sharing published materials. We are grateful to past and present members of the Zipfel lab for discussions, to Tonni Grube Andersen, Diana Gómez De La Cruz, Chitthavalli Y. Harshith, Giuliana Hessler, Yoonyoung Lee, Marie Le Naour--Vernet, Jack Rhodes, Simon Snoeck and Ryan Toth for critical reading of the manuscript, and Tamaryn Ellick for plant growth and care.

## Funding

This research was funded by the University of Zurich (CZ), the Gatsby Charitable Foundation (CZ), the European Research Council under the European Union’s Horizon 2020 research and innovation programme no. 773153 (project ‘IMMUNO-PEPTALK’) (CZ), and the Swiss National Science Foundation grants no. 31003A_182625, 310030_212382 and 320030_228294 (CZ), 310030_205201 (MH) and 320030-231593 (NG). This research was further supported by post-doctoral fellowships from the European Molecular Biology Organization (EMBO; ALTF 1061-2023 to MO), the Planning and Budgeting Committee (VATAT) of the Council for Higher Education in Israel (to MO), and the Swiss National Science Foundation (TMPFP3_224980 to GK).

**Extended Data Fig. 1 | STS1 resembles the SERK ectodomains and is secreted to the apoplast. a,** Alignment of the *Arabidopsis thaliana* STS proteins and SERK ectodomains. Sequences were aligned with MUSCLE and visualized with ESPript 3.2^76^. The region shown here corresponds to the region used to generate the phylogenetic tree in Fig. 1**c**, for all STS- and SERK-related proteins from the species listed in Supplementary Table 2. **b**, Schematic representation of the STS1 protein. SP, signal peptide; LRR, leucine rich repeat domain. Leucine-rich repeat domains detected with LRRsearch^77^. **c**, AlphaFold 3 prediction of mature STS1 (residues 28–218) colored by per-residue pLDDT (left) and the corresponding predicted aligned error (PAE) matrix (right) **d**, Transient expression of STS1-mScarlet-3×FLAG in *Nicotiana benthamiana* reveals accumulation in the apoplast. LTI6b-GFP marks plasma membrane. Arrowheads indicate the space between the plasma membranes of adjacent cells. Scale bars, 5 μm. **e**, Fluorescence intensity profile along the dashed line in **d**. Black arrowheads indicate the positions of the plasma membranes. Confocal Images are representative of at least three independent experiments with similar localization patterns.

**Extended Data Fig. 2 | STS1 binds PEPR1 in an AtPep1-dependent manner. a,** Size-exclusion chromatography (SEC) profiles of purified monomeric PEPR1 ectodomain (ECD) (top) and STS1 (bottom). Monomeric peaks are indicated by black arrowheads. Purified proteins (2 μg each) were analyzed by SDS-PAGE (middle), stained with Coomassie brilliant blue (CBB); molecular mass markers are indicated in kDa. **b,** Overlaid SEC profiles of PEPR1 ECD and STS1 incubated in the presence (orange) or absence (blue) of 1 μM AtPep1. Immunoblot analysis of the SEC fractions is shown below, outlined in the color corresponding to each chromatographic profile. In **a** and **b**, absorbance at 280 nm (mAU) is plotted against elution volume (mL). This assay was performed three times with very similar SEC profiles.

**Extended Data Fig. 3 | STS1 is predicted to bind the PEPR1^ECD^ in a BAK1-like manner and reduces AtPep1-induced BAK1 recruitment. a,** AlphaFold 3 predictions of the BAK1^ECD^–AtPep1–PEPR1^ECD^ and STS1–AtPep1–PEPR1^ECD^ complexes, modeled with the ectodomains of BAK1 and PEPR1. Structures are colored according to pLDDT score. ipTM and pTM scores of each prediction are indicated. **b**, Transient expression of wild type and mutated (L55A) STS1-mScarlet-3×FLAG in *Nicotiana benthamiana*. Both proteins accumulate in the apoplast, indicating that the L55A substitution does not affect STS1 secretion. **c**, Co-immunoprecipitation of NbBAK1-HA with PEPR1-GFP in the presence of increasing amounts of STS1. *N. benthamiana* leaves were co-infiltrated with *Agrobacterium* carrying *35S::PEPR1-GFP* (OD_600_ = 0.6) and *35S::NbBAK1-4×HA* (OD_600_ = 0.4), together with *Agrobacterium* carrying *35S::STS1-mScarlet-3×FLAG* at OD_600_ = 0, 0.05 or 0.1. Leaves were treated with mock or 1 μM AtPep1 for 10 min, 3 days after infiltration. Proteins were affinity-purified with GFP-Trap and analyzed by immunoblotting with anti-GFP, anti-HA and anti-FLAG antibodies. Input, total protein extract; IP, immunoprecipitated. CBB staining shows equal loading. Red asterisk indicates a nonspecific band. Experiments were repeated twice with similar results.

**Extended Data Fig. 4 | CRISPR-Cas9-generated *sts1* and *sts2* alleles and shoot phenotypes of *sts* mutants. a,** Sequences of the *sts1* and *sts2* CRISPR-Cas9 mutant alleles generated in this study. Numbers flanking each sequence indicate nucleotide positions relative to the A of the ATG start codon of the coding sequence. Red underlined letters indicate insertions, red letters indicate base substitution, red minus sign (−) indicates a nucleotide deletion and red boxes indicates a premature stop codon in sequence presented. **b**, Representative images of 4-week-old *sts1-1* and *sts2-1* plants compared with wild-type (Col-0).

**Extended Data Fig. 5 | *STS1* is induced in response to AtPep1 treatment. a,** Heat map of *STS1, STS2* and *BAK1* transcript accumulation in Col-0 seedlings treated with 1 μM AtPep1 for the indicated times. Values are log2 fold change relative to mock-treated seedlings at the corresponding time point, from Bjornson et al.^50^. **b**, Representative images of GUS staining of 2-week-old *STS1pro::GUS* seedlings treated with mock or 1 μM AtPep1 for 6 h. GUS staining was repeated three times with similar results.

**Extended Data Fig. 6 | Brassinolide enhances STS1 binding to the BRI1 ectodomain. a,** Schematic overview of the STS1 binding assays. The immobilized BRI1 ectodomain is shown in dark grey, the injected STS1 ectodomain (analyte) in light grey, and brassinolide (BL) in red. **b**, Grating-coupled interferometry (GCI) binding kinetics of the amine-coupled BRI1 ectodomain with STS1, in the absence or presence of a saturating concentration (1 µM) of BL. Sensorgrams are shown with red traces representing the experimental data and black lines representing the global fits (*n* = 2).

**Extended Data Fig. 7 | STS1 associates with PEPR1 but not with subfamily-XII immune receptors and does not affect flg22-induced ROS production. a,** Co-immunoprecipitation of FLS2-GFP, PEPR1-GFP, EFR-GFP, or MIK2-GFP from transiently transformed *Nicotiana benthamiana* leaves co-expressing STS1-mScarlet-3×FLAG. GFP-tagged proteins were immunoprecipitated with GFP-Trap beads following a 10 min treatment with mock (left lane of each pair) or 1 μM flg22, AtPep1, elf18 or SCOOP12, respectively. Input, total protein extract; IP, immunoprecipitated. **b**, Reactive oxygen species (ROS) production measured over 40 min in a luminol-based assay following treatment with 100 nM flg22 or water (mock) in *N. benthamiana* leaf discs transiently overexpressing *LTI6b-GFP* (control), *NbLRRP1-3×FLAG, STS1-3×FLAG, or STS2-3×FLAG* under the *35S* promoter. Values are the integrated luminescence (relative light units, RLU) accumulated between 5 and 35 min after elicitation. Boxes show the median and interquartile range, whiskers extend to 1.5× the interquartile range, and points are individual wells, with shape denoting the biological replicate (*n* = 4 biological replicates). Genotypes under flg22 were compared by one-way ANOVA blocked on experiment followed by Tukey’s HSD; letters indicate *P_adj_*< 0.05. **c**, Immunoblot of leaf discs from the same experiment, probed with anti-FLAG. Coomassie Brilliant blue (CBB) staining is shown as a loading control. The Co-immunoprecipitation assays were done at least twice with similar results.

**Extended Data Fig. 8 | *STS1* is expressed in the endodermis, and *sts* mutants form a functional Casparian strip. a,b** *Arabidopsis* root expressing *3×mVenus-NLS* (**a**) or *3×mCherry-NLS* (**b**) under the control of the *STS1* promoter in endodermal cells of the differentiation zone. Scale bars, 20 μm. **c**, *CASP1pro::CASP1-GFP* (green) in Col-0, *sts1-1*, and *sts2-1* at the mature stage of the Casparian strip (CS), corresponding to the 18th to 20th endodermal cells after the onset of elongation, in 5-day-old seedlings. **d**, Number of endodermal cells after the onset of elongation required for the establishment of a continuous CASP domain in Col-0, *sts1-1*, and *sts2-1* (*n* ≥ 12 roots). **e**, Quantification of CS discontinuity in Col-0, *sts1-1*, and *sts2-1* carrying *CASP1pro::CASP1-GFP* at the mature stage of the CS (18th to 20th endodermal cells after the onset of elongation) (*n* ≥ 12). In d and e, different letters indicate statistically significant differences among genotypes (one-way ANOVA followed by Tukey’s HSD, *P* < 0.05). **f**, Number of endodermal cells after the onset of elongation until propidium iodide (PI) is blocked from entering the stele, as a measure of apoplastic barrier function, in Col-0, *sts1-1* and sts2-1 (*n* ≥ 12 roots). All experiments were performed three times with similar results.

**Extended Data Fig. 9 | AlphaFold 3 predictions of STS1 ectodomains of SERK co-receptors and subfamily-XII receptors.** Interface confidence (ipTM) from AlphaFold 3 predictions of STS1 in complex with the indicated receptor ectodomains, each modeled with its ligand; SERK ectodomains were modeled with STS1 in the presence of flg22. Open circles are individual models (*n* = 5 per pair); filled diamonds are the mean ipTM. The dashed line marks ipTM = 0.8. STS1 was predicted to form high-confidence interfaces with PSKR1 and subfamily-XI receptor ectodomains (PEPR1, PEPR2, SGN3/GSO1, HAE, HSL3, RGFR1, PXY/TDR), whereas predictions with the ectodomains of subfamily-XII receptors FLS2, EFR and MIK2, and with that of SERK1–SERK5, fell below this threshold.

## Methods

### Plant materials and growth conditions

#### Arabidopsis thaliana

ecotype Columbia (Col-0) was used as wild-type control. All the mutants investigated in this study are in the Col-0 background. Mutants of *sts1* and *sts2* were obtained by CRISPR-Cas9 mutagenesis in this study. All seeds were surface sterilized using chlorine gas for 5–6 h, sown on half-strength Murashige and Skoog (½ MS) media supplemented with 1 % sucrose and 0.9 % agar, stratified for 2–3 days in the dark at 4 °C and moved to a growth chamber with conditions of 16-h day/8-h night at 22 °C/18 °C, respectively. Five-day-old seedlings were transferred into ½ MS agar medium and incubated for an additional 4 days as indicated for the root growth inhibition experiments. For root growth inhibition assays, five-day-old seedlings were transferred to ½ MS agar medium containing the indicated concentrations of AtPep1 or mock and grown for a further 4 d. Two-week-old seedlings were transplanted to soil and grown in a controlled-environment chamber at 150 μmol m⁻² s⁻¹, 60 % relative humidity and 20 °C under a 10-h light cycle, for seed propagation or for *Pseudomonas* infection and ROS production assays as described below.

For Casparian strip phenotyping, the following previously described lines were used: *CASP1pro::CASP1-GFP*^78^ and *cif1 cif2*^26^. The *cif1 cif2 sts1* triple mutant was generated by transforming the *cif1 cif2* background with the CRISPR-Cas9 construct targeting *STS1* described below; homozygous lines were identified by genotyping and Sanger sequencing. The *CASP1pro::CASP1-GFP* reporter was introduced into *sts1* and *sts2* by stable transformation of the respective mutants.

### Plasmid construction and generation of transgenic plants

PCR products were amplified from *Arabidopsis* genomic DNA or cDNA with the primers listed in Supplementary Table 3. All constructs were assembled using the Golden Gate modular cloning system^79^. For the *STS1pro::GUS*, *STS1pro::3×mCherry-NLS* and *STS1pro:: 3×mVenus-NLS* reporters, the *STS1* promoter including the 5′ UTR (1,163 bp) was amplified and combined with the respective reporter module and the *NOS* terminator. For *35S::STS1-3×FLAG* and 35S::*STS1-mScarlet-3×FLAG* the *STS1* coding sequence (exons only) was placed downstream of a double *35S (2x35S)* promoter, fused to 3×FLAG or mScarlet-3×FLAG tag, respectively, and terminated by the *NOS* terminator. *35S::NbLRRP1-3×FLAG* and *35S::STS2-3×FLAG* were assembled in the same way. Level 0 modules carrying the nucleotide substitutions encoding the STS1 L55A, F62A/F146A and D32Y substitutions were synthesized and assembled into binary vectors level 1 as described above. *35S::NbBAK1-4×HA* construct has been described previously^80^. CRISPR-Cas9 constructs targeting *STS1* and *STS2* were assembled into pAGM55261, a Level 2 vector carrying a single guide RNA cassette together with Cas9, a *bar* (BASTA resistance) cassette and the FAST marker. Intron-containing Cas9 was expressed under the control of the *RPS5a* promoter. Guide RNA sequences are listed in Supplementary Table 3.

All promoter and coding sequences were verified by Sanger sequencing. Binary plasmids were introduced into Arabidopsis by *Agrobacterium tumefaciens* (strain GV3101)-mediated floral dipping.

For purification of the PEPR1 ectodomain (ECD), the sequence encoding *Arabidopsis* PEPR1 ECD (residues 29–756) was cloned into the pL1-Nb vector carrying a p19 expression cassette, fused to the NtPR1b signal peptide at the N terminus and to TEV protease cleavage site followed by Strep and 10×His tags at the C terminus. The expression cassette comprised a 35S promoter with a tobacco mosaic virus (TMV) translational enhancer and an *Hsp18.2* terminator. For STS1 purification, the coding sequence of full-length *Arabidopsis* STS1 (residues 1–218) was cloned into the pL1-HEK vector with a C-terminal 10×His tag, under the control of a cytomegalovirus (CMV) promoter with a QBI SP163 translational enhancer and a bovine growth hormone (bGH) polyadenylation signal.

### Affinity enrichment mass spectrometry

AE-MS data, including enrichment statistics across biological replicates, are provided in Supplementary Data Fig. 1 and Supplementary Table 1. Analysis of PEPR1-containing complexes by affinity-enrichment mass spectrometry was carried out using the *pepr1 pepr2/RPS5a::PEPR1-GFP* complementation line^23^. Seeds were surface sterilized and sown to MS-agar plates (see Plant Material and Growth conditions) and plates were incubated at 4 °C for 3 d for seed stratification. Plates were transferred to the growth chamber for 5 d to allow for germination and cotyledon emergence after which seedlings were transferred to liquid culture in 6-well plates at a density of 6-10 seedlings per well containing 5 mL of liquid MS media. Seedlings were cultured in liquid media for 12 d. For each sample, seedlings from two 6-well plates were pooled and treated under vacuum with either mock or 1 μM AtPep1 peptide for 5 min. Treated seedlings were dried, flash-frozen and ground to a fine powder with a mortar and pestle under liquid nitrogen. Powdered tissue was stored at -80 °C as necessary. Four replicate samples were prepared for each condition.

Total protein was extracted from powdered tissue in buffer containing 50 mM Tris-HCl pH 7.5, 150 mM NaCl, 2 mM EDTA, 10 % (v/v) glycerol, 2 mM DTT 1 % (v/v) Igepal, and 1x protease and phosphatase inhibitors (home-made, equivalent to Sigma-Aldrich P9599, P0044, and P5726) at a ratio of 2 mL of buffer per gram of plant tissue. Tissue slurries were incubated at 4 °C with rotation for 30 min, then filtered through two layers of Miracloth (Millipore 475855), followed by centrifugation at 25,000 x *g* for 30 min at 4 °C. Supernatants were collected and protein concentrations were measured by Bradford assays using bovine serum albumin as standard. 15 mL of normalized supernatants were incubated with 20 μL of 50 % (v/v) GFP-Trap (ChromoTek) bead slurry for 2 h with rotation at 4 °C. Beads were collected by centrifugation at 1,000 x *g* for 2 min and supernatants were discarded, followed by four washes with 1 mL of extraction buffer and elution in 1x LDS sample loading buffer (Life Technologies) containing 100 mM DTT with incubation at 80 °C for 10 min.

Eluted proteins were loaded into a 4-12 % NuPAGE acrylamide gel and separated at 200 V until the dye front was 1 cm into the gel. Gels were stained with Instant Blue dye (Abcam) and lanes were excised and diced into 2-mm pieces for in-gel trypsin digestion. Gel pieces were destained by incubating twice for 60 min in destain solution (50 mM ammonium bicarbonate, 50 % (v/v) acetonitrile, ACN). Destained gel pieces were then subjected to three cycles of treatment with 100 % (v/v) ACN and 50 mM ammonium bicarbonate to remove remaining dye ending with acetonitrile. Gel pieces were then incubated in 50 mM ammonium bicarbonate containing 5 mM TCEP-HCl (Tris(2-carboxyethyl)phosphine) and 15 mM chloroacetamide to reduce and alkylate proteins. Gel pieces were then subjected to three further cycles of treatment with 100 % (v/v) ACN and 50 mM ammonium bicarbonate ending with acetonitrile to remove the reduction and alkylation solution. Gel pieces were then dried in a laminar flow hood. Dried gel pieces were treated with 200 μL of 50 mM ammonium bicarbonate containing 200 ng mass spectrometry grade trypsin (Promega) and were incubated overnight at 37 °C to digest proteins. The next day, supernatants containing peptide were recovered and gel pieces were treated with 100 μL 1% (v/v) ACN containing 0.5 % (v/v) formic acid (FA) and sonicated for 5 min to extract any remaining peptides from the gel pieces. This second supernatant was combined with the digested peptides, and peptides were cleaned up using the StageTip method^81^, dried down, and dissolved in 12 μL of MS buffer (3 % ACN, 0.1 % FA) containing 1:20 iRT peptides (Biognosys) and loaded into sample vials.

Liquid chromatography-tandem mass spectrometry (LC-MS/MS) was performed using an M-Class HPLC (Waters) coupled to an Exploris 480 orbitrap mass spectrometer (Thermo Fisher Scientific). Two microliters of each peptide sample were loaded onto a nanoEase M/Z Symmetry C18 100 Å, 5 μm, 180 μm × 20 mm trap column at a flow rate of 15 μL·min−1 in Buffer A (0.1 % formic acid in water) for 2 min. Peptide separation was performed on a nanoEase M/Z HSS C18 T3 Col 100 Å, 1.8 μm, 75 μm × 250 mm analytical column at a flow rate of 300 nL·min−1 using a 110-min gradient from 5 % to 95 % buffer B (buffer B = 0.1 % FA in ACN). Peptides were ionized at a spray voltage of 2.4 kV and a capillary temperature of 270 °C. The mass spectrometer was operated in data-dependent mode with 3 s between master scans. Full scan MS spectra (350–1200 m/z) were collected with a maximum injection time of 45 ms at a resolution of 120,000 and a normalized AGC target of 300 %. Dynamic exclusion was set to 20 s. High-resolution MS2 spectra were collected in the orbitrap with a maximum injection time of 200 ms at 30,000 resolution (isolation window 1.2 m/z), a normalized AGC target of 100 %, and a normalized collision energy of 30 %. Only precursors with charge states from 2 to 7 were selected for fragmentation. The mass spectrometry proteomics data was handled using the local laboratory information management system (LIMS)^82^.

Raw files data were processed using MSFragger (version 4.4.1)^83^ implemented in fragpipe (version 24.0) using default closed-search settings unless otherwise specified. MS/MS spectra were searched against an Arabidopsis database (Araport 11, downloaded February 16, 2026). Trypsin was set as protease, allowing for up to 2 missed cleavages. Carbamidomethylation of cysteines was set as a fixed modification with methionine oxidation, N-terminal acetylation, and phosphorylation of serine, threonine and tyrosine set as variable modifications. Label-free quantification was performed using IonQuant (version 1.11.20)^84^ using default settings implemented in fragpipe with the match between runs feature enabled. The MaxLFQ protein abundances from the fragpipe output were imported into a custom R script for differential abundance analysis using the DEP2 package^85^.

### Protein purification for gel filtration analysis

Agrobacterium tumefaciens strain GV3101 was transformed with the PEPR1 expression construct and cultured in LB medium. The cells were collected by centrifugation, resuspended in infiltration buffer (10 mM MES-KOH pH 5.8, 10 mM MgCl₂), and adjusted to an OD₆₀₀ of 1.0. Leaves of 5-week-old *N. benthamiana* plants were infiltrated with the agrobacterium suspension, harvested 72 h after infiltration, and frozen in liquid nitrogen. One hundred and fifty grams of frozen leaf tissue was pulverized using a mortar and pestle and resuspended in 400 mL lysis buffer (25 mM HEPES-NaOH pH 7.5, 20 mM imidazole, 500 mM NaCl, 0.05 % (w/v) Triton X-100, 1 mM TCEP, 10 mM DTT, 5 mM β-mercaptoethanol, 0.2 mM AEBSF, 0.7 μM bestatin, 0.7 μM pepstatin A, 10 μM leupeptin, 1.4 μM E-64). The lysate was filtered through Miracloth, and insoluble material was removed by centrifugation at 75,000 x *g* for 60 min at 4 °C. The clarified supernatant was passed twice over Strep-Tactin Superflow resin (IBA Lifesciences). The resin was washed with wash buffer (25 mM HEPES-NaOH pH 7.5, 20 mM imidazole, 500 mM NaCl, 1 mM TCEP, 5 mM DTT, and 5 mM β-mercaptoethanol). PEPR1 ECD was eluted with the same buffer supplemented with 2.5 mM desthiobiotin (IBA Lifesciences). The eluate was concentrated and further purified by size-exclusion chromatography using a Superdex 200 Increase 10/300 GL column (Cytiva) equilibrated in SEC buffer (25 mM sodium citrate pH 5.0, 100 mM NaCl). Fractions containing monomeric PEPR1 ECD were pooled, concentrated to 0.2 mg/mL , and snap-frozen until use.

STS1 was expressed in HEK293S GnTI⁻ cells (American Type Culture Collection) cultured in HyClone medium (Cytiva) supplemented with 1 % fetal bovine serum, 0.8 % penicillin–streptomycin, 4 mM L-glutamine, and 0.15 % (w/v) Kolliphor 188. The expression plasmid and PEI MAX were separately diluted in DMEM and mixed at a ratio of 1:2 for transfection. Transfected cells were cultured for 96 h at 37 °C. The culture was centrifuged at 5,000 × g for 15 min at 4 °C, and the supernatant containing secreted STS1 was collected. The supernatant was mixed with an equal volume of 2X wash buffer (40 mM HEPES-NaOH pH 7.5, 200 mM NaCl), and supplemented with 0.2 mM AEBSF, 0.7 μM bestatin, 0.7 μM pepstatin A, 10 μM leupeptin, and 1.4 μM E-64. His-tagged STS1 was captured using Co-NTA resin (Cube Biotech) in a gravity-flow column. The resin was washed with wash buffer (25 mM HEPES-NaOH pH 7.5, 10 mM imidazole, 150 mM NaCl). STS1 was eluted with elution buffer (25 mM HEPES-NaOH pH 7.5, 200 mM imidazole, 150 mM NaCl). The eluate was further purified using a Superdex 200 Increase 16/600 column (Cytiva) equilibrated in SEC buffer. Fractions containing monomeric STS1 were pooled, concentrated to 2 mg/mL, and snap-frozen until use.

To assess interaction between STS1 and PEPR1 ECD, 6 μg of PEPR1 ECD and 14 μg of STS1 were mixed in the presence or absence of 3 μg synthetic AtPep1. The samples were incubated on ice for 1 h and subsequently subjected to a Superdex 200 increase 10/300 GL column (Cytiva) equilibrated in SEC buffer at a flow rate of 0.6 mL/min. Fractions collected during chromatography were analyzed by western blot. PEPR1 ECD and STS1 were detected using StrepMAB-Classic HRP (IBA Lifesciences) and α-poly-His antibody (H1029, Sigma) respectively.

### Protein purification for GCI analysis

Modified pFastBac vectors (Geneva Biotech) encoding the ectodomains of SGN3 (residues 19–870), and PEPR1 (residues 1–767) were adapted from Okuda *et al*^28^. STS1 (27-218) was amplified from *Arabidopsis thaliana* cDNA (ecotype Col-0) and cloned in vector pBB2 containing an N-terminal azurocidin signal peptide and providing tobacco etch virus (TEV) protease cleavable C-terminal Twin-StrepII and 9×His affinity tags. All proteins were expressed in *Trichoplusia ni* (Tnao38 cells, Invitrogen) using the baculovirus system^86^. Tnao38 cells were cultured in SF900 medium (Gibco) to a density of 2.0 × 10⁶ cells/mL and infected with 10 mL of P2 virus. Infected cultures were incubated for 24 h at 28 °C, followed by 48 h at 21 °C with shaking at 110 rpm. Cells were removed by centrifugation at 4,000 × g for 20 min, and the supernatant containing the secreted protein was filtered through a 0.45 μm Durapore filter (Merck). The cleared medium was loaded onto a 5 mL HisTrap Excel Ni²⁺ affinity column (Cytiva) pre-equilibrated in buffer A (50 mM KPi pH 7.8, 250 mM NaCl, 1 mM β-mercaptoethanol). After washing with 25 mL of buffer A, bound protein was eluted directly onto a 5 mL Strep-Tactin XT 4Flow column (IBA) using buffer A supplemented with 250 mM imidazole (pH 8.0). The Strep-Tactin column was washed with 25 mL of wash buffer (20 mM Tris pH 8.0, 250 mM NaCl, 1 mM EDTA), and the protein was eluted with buffer C (10 mM Tris pH 8.0, 150 mM NaCl, 1 mM EDTA, 50 mM biotin; 1× BXT, IBA). To remove the affinity tags, the affinity-purified protein was incubated overnight at 4 °C with TEV protease at an approximate receptor:protease molar ratio of 10:1. The cleaved tag and the TEV protease were removed by a second Ni²⁺ affinity step. The tag-free protein was then further purified by size-exclusion chromatography on a HiLoad 16/600 Superdex 200 pg column (Cytiva) equilibrated in 20 mM sodium citrate pH 5.0, 150 mM NaCl. Peak fractions were pooled, concentrated, and stored at −80 °C.

The oligomeric state of the recombinantly expressed and purified ectodomains of SGN3 and PEPR1, as well as of STS1 was assessed by analytical size-exclusion chromatography. Samples (500 μL) were loaded at concentrations of 14 mg/mL (STS1), 2 mg/mL (PEPR1) and 4 mg/mL (SGN3) onto a Superdex 200 Increase 10/300 GL column (Cytiva) pre-equilibrated in 20 mM citrate pH 5.0, 150 mM NaCl. Proteins were eluted at a flow rate of 0.6 mL/min, and elution was monitored by UV absorbance at 280 nm.

### Grating-coupled interferometry (GCI)

GCI experiments were performed using a WAVEsystem (Creoptix, Malvern Panalytical). Binding interactions involving purified SGN3 and PEPR1 ectodomains and STS1 were measured using 4PCP WAVEchips. Chip conditioning was performed using injections of borate buffer (100 mM sodium borate, pH 9.0, 1 M NaCl; Xantec). SGN3 and PEPR1 ectodomains were immobilized by standard amine coupling. Chips were activated with a 1:1 mixture of 400 mM N-(3-dimethylaminopropyl)-N-ethylcarbodiimide hydrochloride (EDC) and 100 mM N-hydroxysuccinimide (NHS, Xantec). SGN3 and PEPR1 diluted to 100 μg/mL in 10 mM sodium acetate (pH 5.0), were injected onto the activated surface. To minimize non-specific binding, the surface was blocked with 0.5 % (w/v) bovine serum albumin (BSA) in 10 mM sodium citrate (pH 5.0), followed by quenching with 1 M ethanolamine. Kinetic analyses were conducted at room temperature in running buffer (20 mM sodium citrate, pH 5.0, 150 mM NaCl, 0.1 % [v/v] Tween 20). All binding assays were performed by injecting STS1 as analyte in 1:3 serial dilutions over immobilized SGN3 or PEPR1, either alone or in the presence of a constant saturating concentration of CIF2 (100 nM) or AtPep1 (2 μM), respectively. All experiments were performed in duplicate, and blank injections were used for double referencing. Data analysis was performed using the Creoptix WAVEcontrol software (version: 4.7.2) and data were fitted using a 1:1 binding model. Plotting and data representation were performed using R (https://www.r-project.org, version: 4.1.2).

### Transient expression in *N. benthamiana*

*Agrobacterium tumefaciens* strain GV3101 transformed with the appropriate construct was grown overnight in LB medium, collected by centrifugation and resuspended in infiltration medium (10 mM MES-KOH, pH 5.6-5.8, 10 mM MgCl_2_, 100 μM acetosyringone). After 2 h of incubation at room temperature, suspensions were mixed to the final optical densities indicated in the figure legends, together with a strain carrying the p19 silencing suppressor (OD_600_ = 0.1) and infiltrated into the three to four youngest fully expanded leaves of 4- to 5-week-old plants. All proteins expressed in *N. benthamiana* in this study were driven by the 35S promoter.

### Co-immunoprecipitation assays

Strains carrying GFP-tagged RKs or LTI6b (OD_600_ = 0.6), or NbBAK1-4×HA(OD₆₀₀ = 0.4) and STS1-mScarlet-3×FLAG (OD_600_₆₀₀ = 0.4), except for the dose-series experiment in Extended Data Fig. 3c, where *STS1-mScarlet-3×FLAG* was infiltrated at (OD_600_ = 0, 0.05 or 0.1), driven by the 35S promoter and the p19 silencing suppressor (OD_600_ = 0.1) were mixed and co-infiltrated as a single suspension. At 3 days post-infiltration, each infiltrated leaf was divided along the midvein, which was removed, so that mock and elicitor treatments were applied to paired samples derived from the same infiltration event. Leaf halves were vacuum-infiltrated for 2 min with 1 μM AtPep1 (or other elicitors as indicated) in Milli-Q water, or with Milli-Q water alone for as a mock control, kept on paper towels for further 8 min and then flash-frozen in liquid nitrogen. For Arabidopsis coIP experiments, seedlings were grown on ½ MS medium solidified with 0.9 % (w/v) agar for 5 d, transferred to liquid ½ MS medium and grown for a further 7 days. Approximately 100 seedlings per treatment were then treated with liquid ½ MS medium containing 1 μM AtPep1 or with liquid ½ MS medium alone as mock. Ten minutes after treatment, unless otherwise indicated, all samples were blotted dry on paper towels and flash-frozen in liquid nitrogen. Frozen tissue was ground to a fine powder in nitrogen-cooled stainless-steel jars using a Retsch MM300 ball mill. Tissue was thawed in extraction buffer (50 mM Tris-HCl pH 7.5, 150 mM NaCl, 2 mM EDTA, 10 % (v/v) glycerol, 0.1 % (v/v) Igepal CA-630, 1 mM DTT and a 1:100 of an in-house protease inhibitor cocktail equivalent to Sigma-Aldrich P9599) at a ratio of 2 mL buffer per gram of tissue and proteins were solubilized on a rotator at 4 °C for 30 min. Extracts were filtered through two layers of Miracloth and centrifuged at 25,000 x *g* for 30 min at 4 °C to generate a clarified extract. Protein amounts were estimated using the Bradford assay and samples were normalized to contain equal amounts of protein. Protein extracts containing GFP-tagged RKs or LTI6b were incubated with 20 μL of GFP-Trap® Agarose (ChromoTek) for 2 h with gentle mixing at 4 °C to immuno-precipitate receptor complexes. The beads were sedimented by centrifugation at 500 x *g* for 8 min at 4 °C and were subsequently suspended in 1 mL of extraction buffer (see above). The beads were collected at 500 x *g* for 3 min and suspended in 1 mL of extraction buffer eight more times for a total of nine washes. After the last wash was removed, beads were suspended in 2X Laemmli SDS-PAGE loading buffer followed by heating at 75 °C for 10 min. Fifteen microliters of each IP fraction was loaded into an 10 % (v/v) SDS-PAGE gel and proteins were separated for 100-120 min at 130 V followed by transfer to PVDF membrane for immunoblotting with anti-GFP (B-2) (Santa Cruz 9996), ANTI-FLAG® M2-Peroxidase (HRP) antibody (Sigma-Aldrich A8592), or mouse anti RFP Monoclonal antibody (ChromoTek 6G6) (AB_2631395) and/or anti-BAK1 (custom antibody produced by Genscript, R16000) antibody or Anti-HA-Peroxidase, High Affinity (Roche-12013819001).

### Structural visualization and model analysis

AlphaFold 3 structural predictions were generated using AlphaFold Server (http://www.alphafoldserver.com)^43^. RMSD calculations were performed using UCSF ChimeraX^87^, and interface residue analyses using ChimeraX and PyMOL^88^, retrieved from (http://www.pymol.org/pymol).

### Phylogenetic analysis

For all sequences, the ectodomain region used for phylogenetic analysis was defined as the region from the first residue after the predicted signal peptide cleavage site to the last residue of the C-terminal LRR capping domain. Signal peptides were predicted with SignalP 6.0^89^. The end of the capping domain was set at BAK1 P201 based on the BAK1 ectodomain crystal structure (PDB 4MN8^45^), and the aligned position was used as the endpoint for all other SERK and STS sequences. Sequences are listed in Supplementary Table 2. Sequences of all STS and SERK family members were aligned with MUSCLE in MEGA X^90^. A maximum-likelihood tree was inferred from this alignment with IQ-TREE 2^91^, using the best-fit substitution model selected by ModelFinder^92^. Branch support was assessed with 1,000 ultrafast bootstrap replicates^93^, and nodes with ultrafast bootstrap support below 70 % were collapsed. Trees were visualized and drawn in the Interactive Tree of Life (iTOL)^94^, and branches colored with Python scripts.

### Chlorophyll quantification

Chlorophyll was extracted from leaf discs of 4-week-old Arabidopsis plants. For each sample, six leaf discs (4-mm diameter) were pooled and ground with glass beads in 1 mL of 95 % (v/v) ethanol. After centrifugation to clear the extract, absorbance of the supernatant was measured at 649 and 664 nm, with 95 % ethanol as the blank. Total chlorophyll (a + b) concentration was calculated as described previously^95^: total Chlorophyll (μg mL⁻¹) = 5.24 × A_664_ + 22.24 × A_649_ and normalized to [leaf disc area (μg cm⁻²) / fresh weight (μg g⁻¹ FW)]. 4 biological replicates were analyzed per genotype.

### Bacterial infection assays

Four-week-old plants were syringe-infiltrated with *Pst* DC3000 diluted in 10 mM MgCl₂ to an optical density (OD_600_= 0.0002). *Pst* DC3000 colonies were plated on King’s B agar plates supplemented with rifampin and grown at 28 °C for 2 days. Leaf discs were taken from infected plant tissue and homogenized in 200 μL of 10 mM MgCl_2_. Serial dilutions of the homogenate were plated on King’s B agar plates with rifampin. After 3 days of incubation, colonies were counted.

### ROS burst assays

ROS burst assays were conducted as previously described^96^. Briefly, leaf discs were harvested from 3- to 4-week-old *N. benthamiana* 48 h after agrobacterium infiltration and floated on 100 μL distilled water overnight in dark conditions in white 96-well plates (Greiner Bio-One). The water or solution was replaced with ROS assay solution (5 μM L-012 (FUJIFILM Wako Chemicals), 20 μg mL^−1^ horseradish peroxidase (Sigma, 77332)) with or without the addition of flg22 as indicated in the figure legends. Immediately following the addition of the assay solution, light emission from the plate was measured using a Multimode plate Reader (Tristar 3, Bethold). For kinetic analyses, RLUs were collected at 1-min intervals for the times indicated in the figure legends.

### Peptide treatments for Casparian strip phenotyping

CIF2 peptide was dissolved in sterile MilliQ water at a stock concentration of 1 mM. Peptides were diluted into molten ½ MS agar medium to the indicated final concentrations. Treatments were performed as described^97^: seedlings were germinated and grown vertically for 5 d on a sterile mesh placed on ½ MS agar plates, and the mesh was then transferred to fresh ½ MS plates containing CIF2 at 10 nM, 100 nM or 1 μM in the medium, or to plates without peptide as a mock control, for 3 h prior to fixation and staining.

### Lignin staining and tissue clearing

Lignin was visualised with Basic Fuchsin after ClearSee clearing, as described^97,98^. Seedlings were fixed in 4 % (w/v) paraformaldehyde in 1x PBS for 1 h at room temperature with gentle agitation and washed twice for 1 min in 1x PBS. Fixed seedlings were transferred to ClearSee and cleared for 1 d at room temperature with gentle agitation, and then stained overnight in ClearSee containing 0.2 % (w/v) Basic Fuchsin and 0.1 % (w/v) Calcofluor White, which counterstains cellulosic cell walls and was used to outline the endodermal cells and to locate the Casparian strip. Stained seedlings were transferred to fresh ClearSee overnight and to fresh ClearSee again on the following day before imaging.

### Confocal microscopy for Casparian strip phenotyping

Imaging was performed on a Leica Stellaris 5 WLL IR confocal laser scanning microscope equipped with an HC PL APO CS2 63×/1.20 water-immersion objective, using sequential scanning and HyD S detectors in photon-counting mode. Calcofluor White was excited at 405 nm (1.40 % laser power) and detected at 410–441 nm; Basic Fuchsin was excited at 561 nm (2.00 % laser power) and detected at 603–620 nm. Images compared between genotypes or treatments were acquired within the same session using identical settings, including laser power, detector gain and root developmental stage. Lignin deposition was recorded both at the endodermal surface and in median optical sections of the same root.

### Developmental staging of the endodermis

Endodermal cells were counted from the onset of elongation, defined as the first endodermal cell in a file whose length exceeded twice its width. Lignin phenotypes were scored at the differentiating stage of the Casparian strip (10th endodermal cell after the onset of elongation) and at the mature stage (18th to 20th endodermal cell after the onset of elongation), as indicated in the figure legends.

### Propidium iodide penetration assay

Propidium iodide (PI) penetration assays were performed as previously described^99^. Five-day-old seedlings were incubated in 10 μg/mL PI for 10 min, rinsed in water and imaged by confocal microscopy. PI exclusion was scored as the endodermal cell position at which the PI signal was no longer detected on the stele side of the endodermis, counted from the onset of elongation. Roots lacking a functional barrier, in which PI penetrated up to the root–hypocotyl junction, were categorised as “near hypocotyl”.

### Quantification of Casparian strip discontinuities

Quantification of Casparian strip discontinuities was performed on maximum projections of *CASP1pro::CASP1-GFP* overview images in Fiji/ImageJ, as described^78,97^. The Casparian strip network was thresholded to separate signal from background, and the number of discontinuities (“holes”) was normalised to total Casparian strip length and expressed as holes per 100 μm. Each data point represents one overview image. The number of endodermal cells after the onset of elongation required to establish a continuous CASP1 domain was scored on the same images.

### Statistical analyses

Statistical analyses of root growth inhibition, chlorophyll loss, infection assays and ROS production were performed in R (version 4.4.1). Root growth inhibition was analyzed separately within each AtPep1 concentration by two-way ANOVA with experiment as a blocking factor, followed by Dunnett’s test against Col-0. Chlorophyll content and bacterial titers were analyzed by one-way ANOVA followed by Dunnett’s test against Col-0. ROS production was analyzed by one-way ANOVA with experiment as a blocking factor, followed by Tukey’s HSD. Statistical analyses of Casparian strip phenotypes were performed in GraphPad Prism. Differences among genotypes were assessed by one-way ANOVA followed by Tukey’s HSD post hoc test; sample sizes and significance thresholds are given in the corresponding figure legends.

### Use of AI tools

Codes for the statistical analyses (R) and for drawing the phylogenetic tree figures (Python) were written with the assistance of a large language model (Claude Opus 5.5, Anthropic). All outputs were checked by the authors, who take full responsibility for the analyses and figures.

## References

1. DeFalco, T. A. & Zipfel, C. Molecular mechanisms of early plant pattern-triggered immune signaling. Molecular cell 81, 3449–3467 (2021).

2. Xie, Y., Shan, L. & He, P. Cell surface receptors integrate plant immunity, stress adaptation, and nutrient acquisition. Trends in Plant Science (2026).

3. Hohmann, U. et al. Mechanistic basis for the activation of plant membrane receptor kinases by SERK-family coreceptors. Proceedings of the National Academy of Sciences 115, 3488– 3493 (2018).

4. Bender, K. W. & Zipfel, C. Paradigms of receptor kinase signaling in plants. Biochemical Journal 480, 835–854 (2023).

5. Gómez-Gómez, L. & Boller, T. FLS2: an LRR receptor–like kinase involved in the perception of the bacterial elicitor flagellin in Arabidopsis. Molecular cell 5, 1003–1011 (2000).

6. Chinchilla, D. et al. A flagellin-induced complex of the receptor FLS2 and BAK1 initiates plant defence. Nature 448, 497–500 (2007).

7. Zipfel, C. et al. Perception of the bacterial PAMP EF-Tu by the receptor EFR restricts Agrobacterium-mediated transformation. Cell 125, 749–760 (2006).

8. Nam, K. H. & Li, J. BRI1/BAK1, a receptor kinase pair mediating brassinosteroid signaling. Cell 110, 203–212 (2002).

9. Wang, Z.-Y., Seto, H., Fujioka, S., Yoshida, S. & Chory, J. BRI1 is a critical component of a plasma-membrane receptor for plant steroids. Nature 410, 380–383 (2001).

10. Roux, M. et al. The Arabidopsis leucine-rich repeat receptor–like kinases BAK1/SERK3 and BKK1/SERK4 are required for innate immunity to hemibiotrophic and biotrophic pathogens. The Plant Cell 23, 2440–2455 (2011).

11. Schulze, B. et al. Rapid heteromerization and phosphorylation of ligand-activated plant transmembrane receptors and their associated kinase BAK1. Journal of Biological Chemistry 285, 9444–9451 (2010).

12. Postel, S. et al. The multifunctional leucine-rich repeat receptor kinase BAK1 is implicated in Arabidopsis development and immunity. European journal of cell biology 89, 169–174 (2010).

13. Wu, H. et al. Mechanistic study of SCOOPs recognition by MIK2–BAK1 complex reveals the role of N-glycans in plant ligand–receptor–coreceptor complex formation. Nature plants 10, 1984–1998 (2024).

14. Jia, F. et al. N-glycosylation facilitates the activation of a plant cell-surface receptor. Nature plants 10, 2014–2026 (2024).

15. Snoeck, S. et al. Leveraging coevolutionary insights and AI-based structural modeling to unravel receptor–peptide ligand-binding mechanisms. Proceedings of the National Academy of Sciences 121, e2400862121 (2024).

16. Hou, S. et al. The Arabidopsis MIK2 receptor elicits immunity by sensing a conserved signature from phytocytokines and microbes. Nature communications 12, 5494 (2021).

17. Yang, H. et al. Subtilase-mediated biogenesis of the expanded family of SERINE RICH ENDOGENOUS PEPTIDES. Nature plants 9, 2085–2094 (2023).

18. Yamaguchi, Y., Pearce, G. & Ryan, C. A. The cell surface leucine-rich repeat receptor for At Pep1, an endogenous peptide elicitor in Arabidopsis, is functional in transgenic tobacco cells. Proceedings of the National Academy of Sciences 103, 10104–10109 (2006).

19. Li, J. et al. BAK1, an Arabidopsis LRR receptor-like protein kinase, interacts with BRI1 and modulates brassinosteroid signaling. Cell 110, 213–222 (2002).

20. Krol, E. et al. Perception of the Arabidopsis danger signal peptide 1 involves the pattern recognition receptor AtPEPR1 and its close homologue AtPEPR2. Journal of Biological Chemistry 285, 13471–13479 (2010).

21. Yamaguchi, Y., Huffaker, A., Bryan, A. C., Tax, F. E. & Ryan, C. A. PEPR2 is a second receptor for the Pep1 and Pep2 peptides and contributes to defense responses in Arabidopsis. The Plant Cell 22, 508–522 (2010).

22. Huffaker, A. et al. Plant elicitor peptides are conserved signals regulating direct and indirect antiherbivore defense. Proceedings of the National Academy of Sciences 110, 5707–5712 (2013).

23. Ortiz-Morea, F. A. et al. Danger-associated peptide signaling in Arabidopsis requires clathrin. Proceedings of the National Academy of Sciences 113, 11028–11033 (2016).

24. Gully, K., Hander, T., Boller, T. & Bartels, S. Perception of Arabidopsis At Pep peptides, but not bacterial elicitors, accelerates starvation-induced senescence. Frontiers in plant science 6, 14 (2015).

25. Claus, L. A. N. et al. Endocytosis of the damage-associated molecular pattern receptor PEPR1 is BAK1-dependent. Journal of Integrative Plant Biology 68, 516–534 (2026).

26. Doblas, V. G. et al. Root diffusion barrier control by a vasculature-derived peptide binding to the SGN3 receptor. Science 355, 280–284 (2017).

27. Nakayama, T. et al. A peptide hormone required for Casparian strip diffusion barrier formation in Arabidopsis roots. Science 355, 284–286 (2017).

28. Okuda, S. et al. Molecular mechanism for the recognition of sequence-divergent CIF peptides by the plant receptor kinases GSO1/SGN3 and GSO2. Proceedings of the National Academy of Sciences 117, 2693–2703 (2020).

29. Furumizu, C. & Aalen, R. B. Peptide signaling through leucine-rich repeat receptor kinases: insight into land plant evolution. New Phytologist 238, 977–982 (2023).

30. Zhang, H., Han, Z., Song, W. & Chai, J. Structural insight into recognition of plant peptide hormones by receptors. Molecular plant 9, 1454–1463 (2016).

31. Hohmann, U., Lau, K. & Hothorn, M. The structural basis of ligand perception and signal activation by receptor kinases. Annual review of plant biology 68, 109–137 (2017).

32. Man, J., Gallagher, J. P. & Bartlett, M. Structural evolution drives diversification of the large LRR-RLK gene family. new phytologist 226, 1492–1505 (2020).

33. Tang, J. et al. Structural basis for recognition of an endogenous peptide by the plant receptor kinase PEPR1. Cell research 25, 110–120 (2015).

34. Cutler, S. R., Ehrhardt, D. W., Griffitts, J. S. & Somerville, C. R. Random GFP∷ cDNA fusions enable visualization of subcellular structures in cells of Arabidopsis at a high frequency. Proceedings of the National Academy of Sciences 97, 3718–3723 (2000).

35. Tornero, P. et al. Characterization of LRP, a leucine-rich repeat (LRR) protein from tomato plants that is processed during pathogenesis. The Plant Journal 10, 315–330 (1996).

36. Zhou, L. et al. A novel simple extracellular leucine-rich repeat (eLRR) domain protein from rice (OsLRR1) enters the endosomal pathway and interacts with the hypersensitive-induced reaction protein 1 (OsHIR1). Plant, cell & environment 32, 1804–1820 (2009).

37. Zhu, L. et al. A conserved extracellular LRR-only protein disrupts BAK1-mediated immune receptor formation to negatively regulate plant immunity. New Phytologist 250, 1183–1199 (2026).

38. Zhu, F.-Y. et al. Sorghum extracellular leucine-rich repeat protein SbLRR2 mediates lead tolerance in transgenic Arabidopsis. Plant and cell physiology 54, 1549–1559 (2013).

39. Kuai, P. et al. Identification and knockout of a herbivore susceptibility gene enhances planthopper resistance and increases rice yield. Nature Food 5, 846–859 (2024).

40. Jung, H. W. & Hwang, B. K. The leucine-rich repeat (LRR) protein, CaLRR1, interacts with the hypersensitive induced reaction (HIR) protein, CaHIR1, and suppresses cell death induced by the CaHIR1 protein. Molecular Plant Pathology 8, 503–514 (2007).

41. Zuo, N. et al. Fungal CFEM effectors negatively regulate a maize wall-associated kinase by interacting with its alternatively spliced variant to dampen resistance. Cell reports 41, (2022).

42. Jacques, A. et al. NtLRP1, a tobacco leucine-rich repeat gene with a possible role as a modulator of the hypersensitive response. Molecular plant-microbe interactions 19, 747–757 (2006).

43. Abramson, J. et al. Accurate structure prediction of biomolecular interactions with AlphaFold 3. Nature 630, 493–500 (2024).

44. Hohmann, U. & Hothorn, M. Crystal structure of the leucine-rich repeat ectodomain of the plant immune receptor kinase SOBIR1. Biological Crystallography 75, 488–497 (2019).

45. Sun, Y. et al. Structural basis for flg22-induced activation of the Arabidopsis FLS2-BAK1 immune complex. Science 342, 624–628 (2013).

46. Huffaker, A., Pearce, G. & Ryan, C. A. An endogenous peptide signal in Arabidopsis activates components of the innate immune response. Proceedings of the National Academy of Sciences 103, 10098–10103 (2006).

47. Tintor, N. et al. Layered pattern receptor signaling via ethylene and endogenous elicitor peptides during Arabidopsis immunity to bacterial infection. Proceedings of the National Academy of Sciences 110, 6211–6216 (2013).

48. Ross, A. et al. The Arabidopsis PEPR pathway couples local and systemic plant immunity. The EMBO journal 33, 62–75 (2014).

49. Yamada, K. et al. Danger peptide receptor signaling in plants ensures basal immunity upon pathogen-induced depletion of BAK1. The EMBO journal 35, 5 (2016).

50. Bjornson, M., Pimprikar, P., Nürnberger, T. & Zipfel, C. The transcriptional landscape of Arabidopsis thaliana pattern-triggered immunity. Nature plants 7, 579–586 (2021).

51. Caregnato, A. et al. A mechanistic framework for the recognition of chemically diverse brassinosteroids by BRI1-family receptor kinases. Nature Plants 1–17 (2026).

52. Fujita, S. et al. SCHENGEN receptor module drives localized ROS production and lignification in plant roots. The EMBO journal 39, EMBJ2019103894 (2020).

53. Couto, D. & Zipfel, C. Regulation of pattern recognition receptor signalling in plants. Nature Reviews Immunology 16, 537–552 (2016).

54. He, Z., Webster, S. & He, S. Y. Growth–defense trade-offs in plants. Current Biology 32, R634– R639 (2022).

55. Mantovani, A., Locati, M., Vecchi, A., Sozzani, S. & Allavena, P. Decoy receptors: a strategy to regulate inflammatory cytokines and chemokines. Trends in immunology 22, 328–336 (2001).

56. Hohmann, U., Nicolet, J., Moretti, A., Hothorn, L. A. & Hothorn, M. The SERK3 elongated allele defines a role for BIR ectodomains in brassinosteroid signalling. Nature Plants 4, 345–351 (2018).

57. Halter, T. et al. The leucine-rich repeat receptor kinase BIR2 is a negative regulator of BAK1 in plant immunity. Current Biology 24, 134–143 (2014).

58. Imkampe, J. et al. The Arabidopsis leucine-rich repeat receptor kinase BIR3 negatively regulates BAK1 receptor complex formation and stabilizes BAK1. The Plant Cell 29, 2285– 2303 (2017).

59. Sampaio, F. R. et al. LRR-RLK subfamily II of coreceptors: emerging, non-canonical and canonical roles in plant antiviral immunity and development. Frontiers in Plant Science 16, 1694090 (2025).

60. Li, B. et al. The receptor-like kinase NIK1 targets FLS2/BAK1 immune complex and inversely modulates antiviral and antibacterial immunity. Nature communications 10, 4996 (2019).

61. Zhu, W. et al. NIK receptor kinases propagate phytocytokine-triggered immunity by driving early phosphorylation events. Nature Plants 1–14 (2026).

62. Stegmann, M. et al. The receptor kinase FER is a RALF-regulated scaffold controlling plant immune signaling. Science 355, 287–289 (2017).

63. Xiao, Y. et al. Mechanisms of RALF peptide perception by a heterotypic receptor complex. Nature 572, 270–274 (2019).

64. Mang, H. et al. Differential regulation of two-tiered plant immunity and sexual reproduction by ANXUR receptor-like kinases. The Plant Cell 29, 3140–3156 (2017).

65. Yeh, Y.-H. et al. The Arabidopsis malectin-like/LRR-RLK IOS1 is critical for BAK1-dependent and BAK1-independent pattern-triggered immunity. The Plant Cell 28, 1701–1721 (2016).

66. Li, G., Peng, Y., Sun, M., Qin, Z. & Dai, S. Crosstalk and reciprocal regulation of phosphorylation and ubiquitination mediated by receptor-like kinases and U-box E3 ligases during plant growth and environmental stress responses. Plant Communications 7, (2026).

67. Ali, H., et al. Fungal secreted leucine-rich repeat proteins suppress plant immunity to enhance colonisation. PLOS Pathogens 22, e1014823 (2026).

68. Santiago, J. et al. Mechanistic insight into a peptide hormone signaling complex mediating floral organ abscission. Elife 5, e15075 (2016).

69. Cheng, Z. J. et al. The Arabidopsis ARF3-AIP1/2-SAP18 module specifies the root stem cell niche in response to auxin. The Plant Cell 38, koag108 (2026).

70. Stahl, Y. et al. Moderation of Arabidopsis root stemness by CLAVATA1 and ARABIDOPSIS CRINKLY4 receptor kinase complexes. Current biology 23, 362–371 (2013).

71. Stahl, Y., Wink, R. H., Ingram, G. C. & Simon, R. A signaling module controlling the stem cell niche in Arabidopsis root meristems. Current biology 19, 909–914 (2009).

72. Song, W. et al. Signature motif-guided identification of receptors for peptide hormones essential for root meristem growth. Cell Research 26, 674–685 (2016).

73. Ou, Y. et al. RGF1 INSENSITIVE 1 to 5, a group of LRR receptor-like kinases, are essential for the perception of root meristem growth factor 1 in Arabidopsis thaliana. Cell research 26, 686–698 (2016).

74. Shinohara, H., Mori, A., Yasue, N., Sumida, K. & Matsubayashi, Y. Identification of three LRR-RKs involved in perception of root meristem growth factor in Arabidopsis. Proceedings of the National Academy of Sciences 113, 3897–3902 (2016).

75. Depuydt, S. et al. Suppression of Arabidopsis protophloem differentiation and root meristem growth by CLE45 requires the receptor-like kinase BAM3. Proceedings of the National Academy of Sciences 110, 7074–7079 (2013).

76. Robert, X. & Gouet, P. Deciphering key features in protein structures with the new ENDscript server. Nucleic acids research 42, W320–W324 (2014).

77. Bej, A. et al. LRRsearch: an asynchronous server-based application for the prediction of leucine-rich repeat motifs and an integrative database of NOD-like receptors. Computers in biology and medicine 53, 164–170 (2014).

78. Roppolo, D. et al. A novel protein family mediates Casparian strip formation in the endodermis. Nature 473, 380–383 (2011).

79. Engler, C. et al. A golden gate modular cloning toolbox for plants. ACS synthetic biology 3, 839–843 (2014).

80. Zhang, S. et al. Reverse engineering of the pattern recognition receptor FLS2 reveals key design principles of broader recognition spectra against evading flg22 epitopes. Nature plants 11, 1642–1657 (2025).

81. Rappsilber, J., Mann, M. & Ishihama, Y. Protocol for micro-purification, enrichment, pre-fractionation and storage of peptides for proteomics using StageTips. Nature protocols 2, 1896–1906 (2007).

82. Türker, C. et al. B-Fabric: the Swiss Army Knife for life sciences. in Proceedings of the 13th International Conference on Extending Database Technology 717–720 (2010).

83. Kong, A. T., Leprevost, F. V., Avtonomov, D. M., Mellacheruvu, D. & Nesvizhskii, A. I. MSFragger: ultrafast and comprehensive peptide identification in mass spectrometry–based proteomics. Nature methods 14, 513–520 (2017).

84. Yu, F., Haynes, S. E. & Nesvizhskii, A. I. IonQuant enables accurate and sensitive label-free quantification with FDR-controlled match-between-runs. Molecular & Cellular Proteomics 20, (2021).

85. Feng, Z., Fang, P., Zheng, H. & Zhang, X. DEP2: an upgraded comprehensive analysis toolkit for quantitative proteomics data. Bioinformatics 39, btad526 (2023).

86. Hashimoto, Y., Zhang, S. & Blissard, G. W. Ao38, a new cell line from eggs of the black witch moth, Ascalapha odorata (Lepidoptera: Noctuidae), is permissive for AcMNPV infection and produces high levels of recombinant proteins. BMC biotechnology 10, 50 (2010).

87. Pettersen, E. F. et al. UCSF ChimeraX: Structure visualization for researchers, educators, and developers. Protein science 30, 70–82 (2021).

88. DeLano, W. L. & others. Pymol: An open-source molecular graphics tool. CCP4 Newsl. protein crystallogr 40, 82–92 (2002).

89. Teufel, F. et al. SignalP 6.0 predicts all five types of signal peptides using protein language models. Nature biotechnology 40, 1023–1025 (2022).

90. Kumar, S., Stecher, G., Li, M., Knyaz, C. & Tamura, K. MEGA X: molecular evolutionary genetics analysis across computing platforms. Molecular biology and evolution 35, 1547–1549 (2018).

91. Minh, B. Q. et al. IQ-TREE 2: new models and efficient methods for phylogenetic inference in the genomic era. Molecular biology and evolution 37, 1530–1534 (2020).

92. Kalyaanamoorthy, S., Minh, B. Q., Wong, T. K., Von Haeseler, A. & Jermiin, L. S. ModelFinder: fast model selection for accurate phylogenetic estimates. Nature methods 14, 587–589 (2017).

93. Hoang, D. T., Chernomor, O., Von Haeseler, A., Minh, B. Q. & Vinh, L. S. UFBoot2: improving the ultrafast bootstrap approximation. Molecular biology and evolution 35, 518–522 (2018).

94. Letunic, I. & Bork, P. Interactive Tree of Life (iTOL) v6: recent updates to the phylogenetic tree display and annotation tool. Nucleic acids research 52, W78–W82 (2024).

95. Lichtenthaler, H. K. & Buschmann, C. Chlorophylls and carotenoids: Measurement and characterization by UV-VIS spectroscopy. Current protocols in food analytical chemistry 1, F4–3 (2001).

96. Kadota, Y. et al. Direct regulation of the NADPH oxidase RBOHD by the PRR-associated kinase BIK1 during plant immunity. Molecular cell 54, 43–55 (2014).

97. Ma, Y. et al. Comparisons of two receptor-MAPK pathways in a single cell-type reveal mechanisms of signalling specificity. Nature plants 10, 1343–1362 (2024).

98. Ursache, R., Andersen, T. G., Marhavỳ, P. & Geldner, N. A protocol for combining fluorescent proteins with histological stains for diverse cell wall components. The Plant Journal **93**, 399– 412 (2018).

99. Alassimone, J., Naseer, S. & Geldner, N. A developmental framework for endodermal differentiation and polarity. Proceedings of the National Academy of Sciences 107, 5214– 5219 (2010).

