## Supplementary Figures for "A conserved secreted extracellular LRR protein buffers plant peptide signaling"

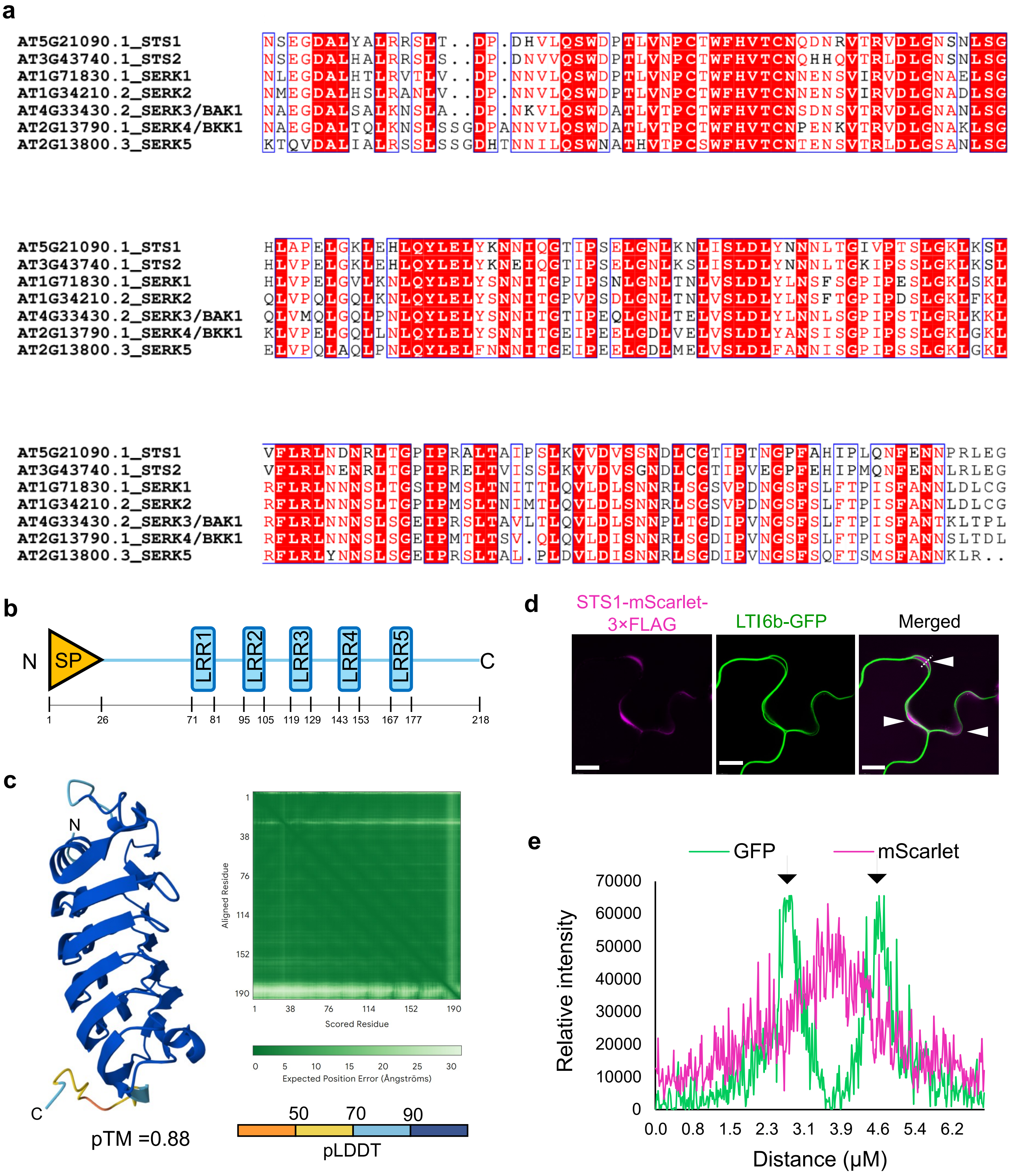



**Extended Data Fig.1 | STS1 resembles the SERK ectodomains and is secreted to the apoplast.**

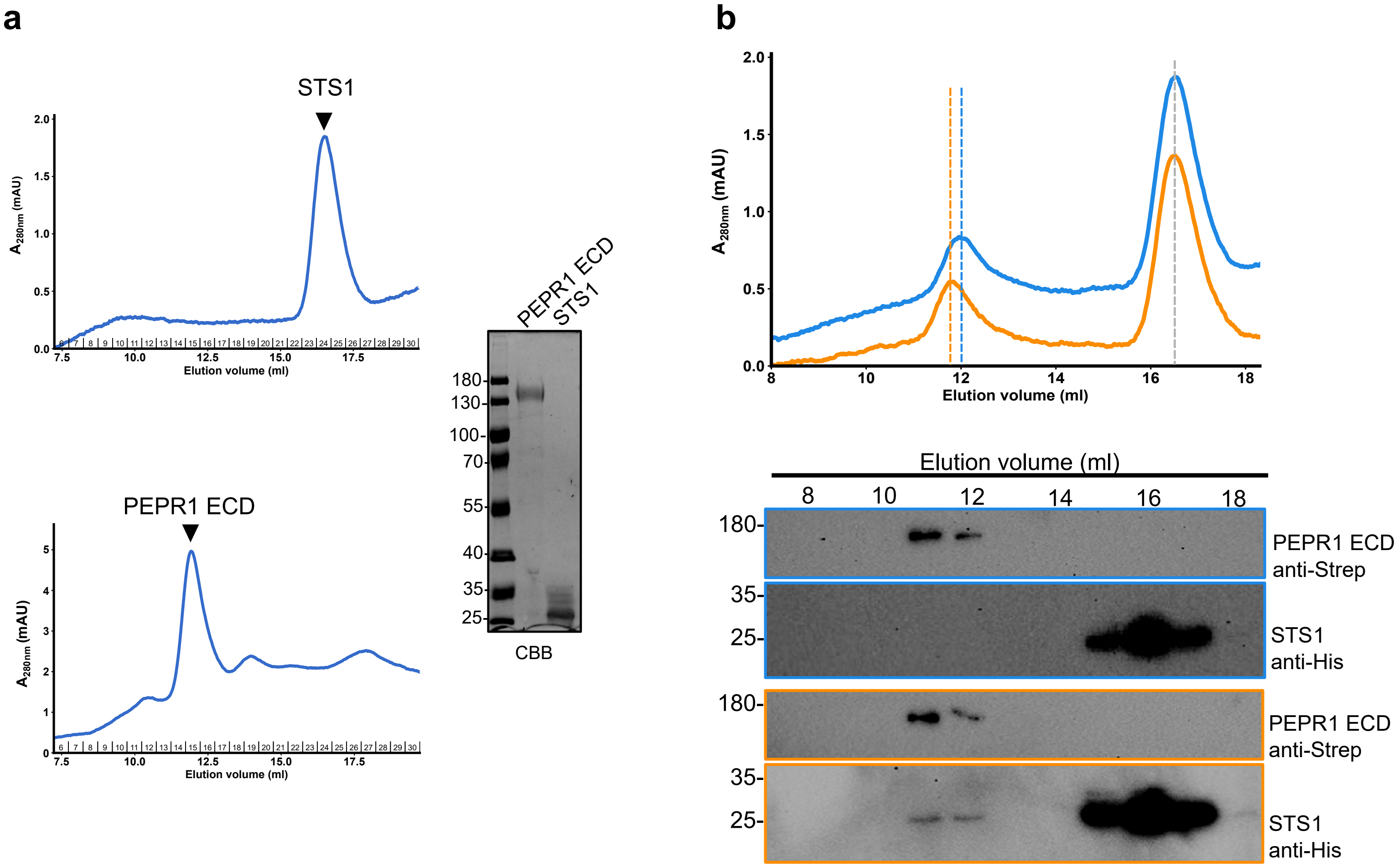


**Extended Data Fig.2 | STS1 binds PEPR1 in an AtPep1-dependent manner.**

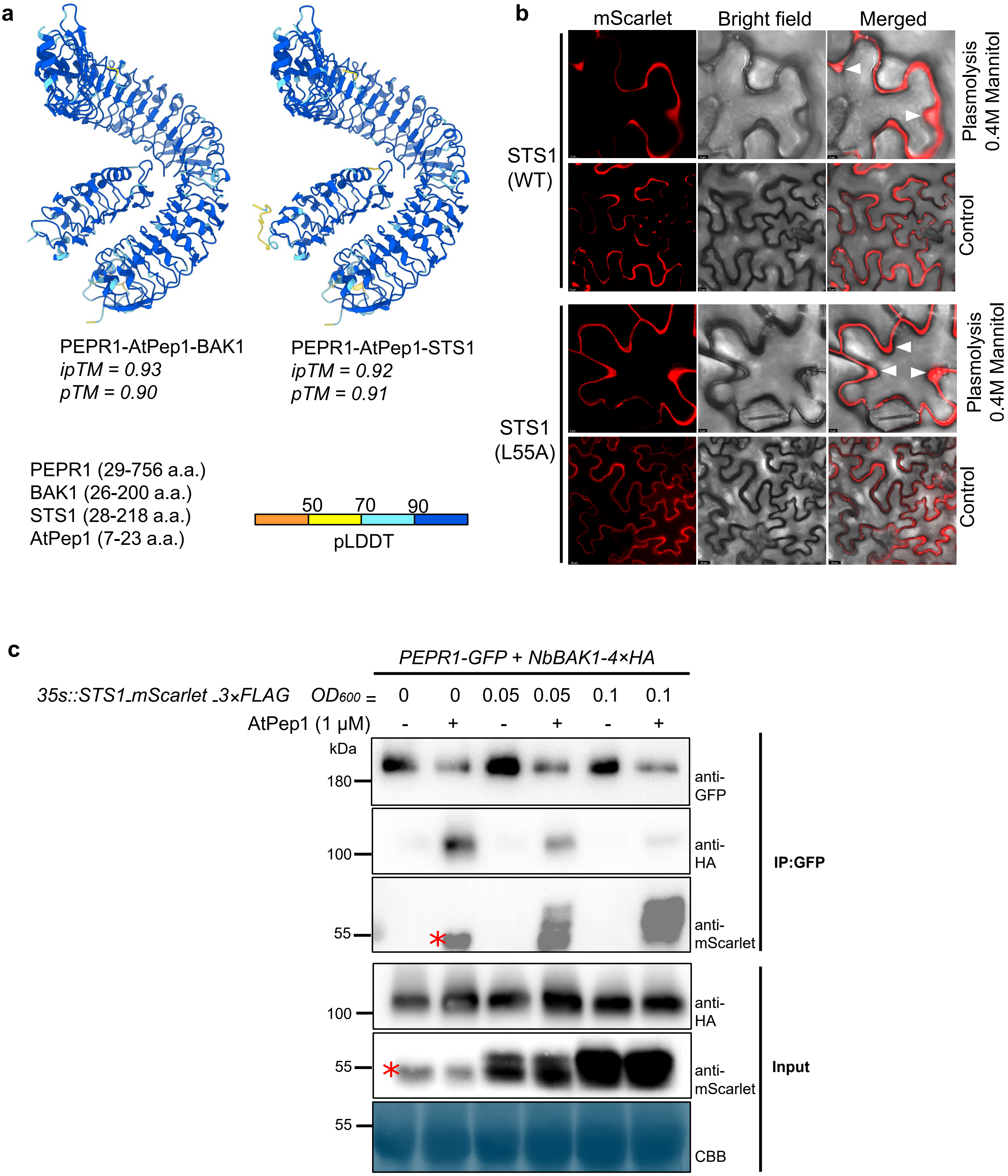



**Extended Data Fig. 3 | STS1 is predicted to bind the $PEPR1^{ECD}$ in a BAK1-like manner and reduces AtPep1-induced BAK1 recruitment.**

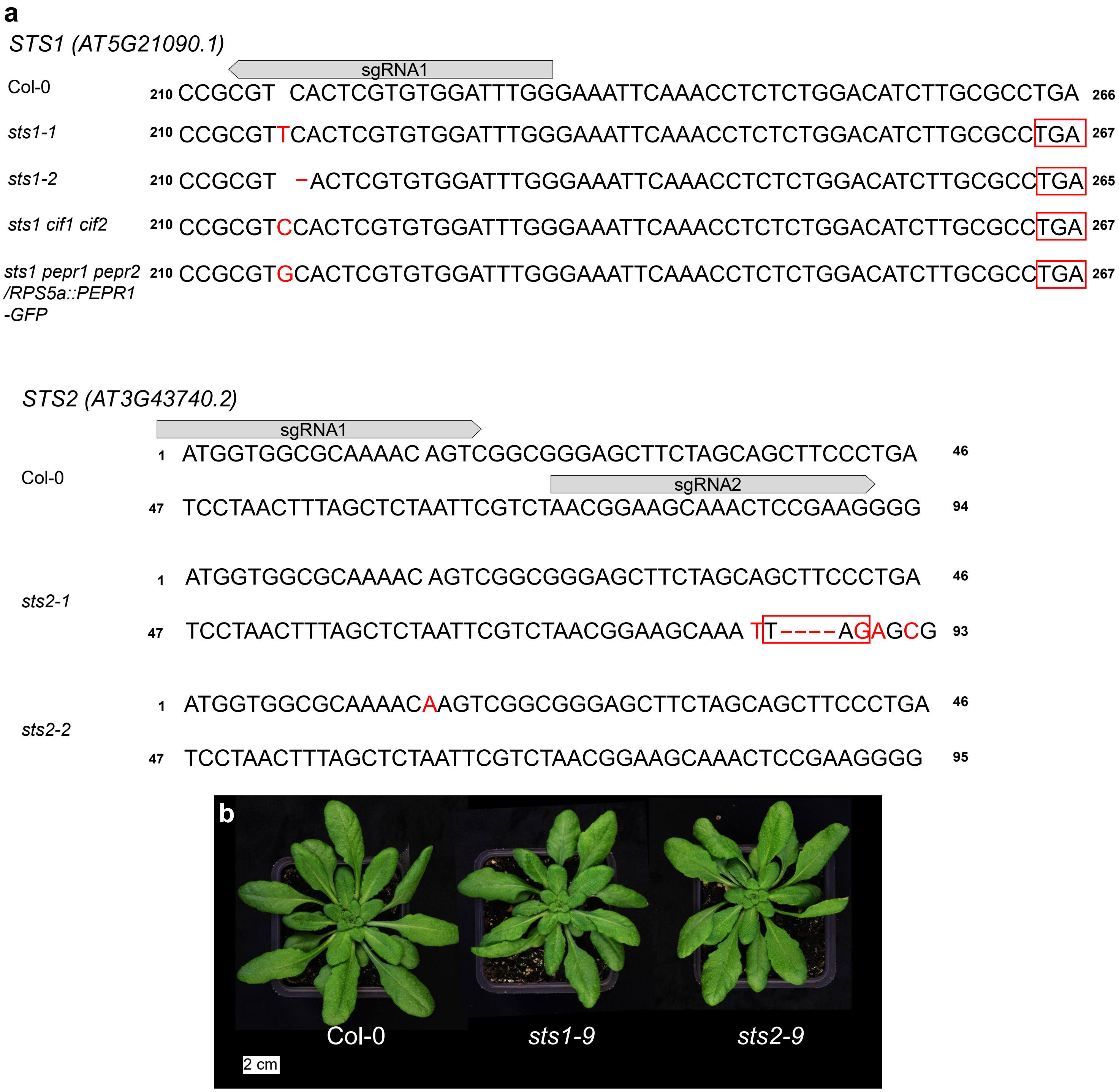



**Extended Data Fig.4 | CRISPR–Cas9-generated *sts1* and *sts2* alleles and shoot phenotypes of *sts* mutants.**

**a**

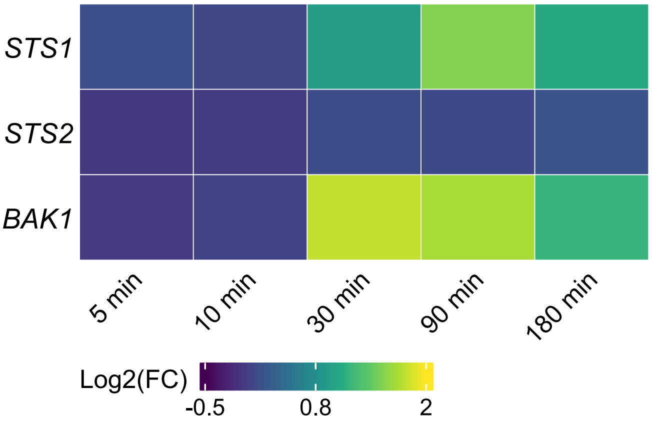


**b**

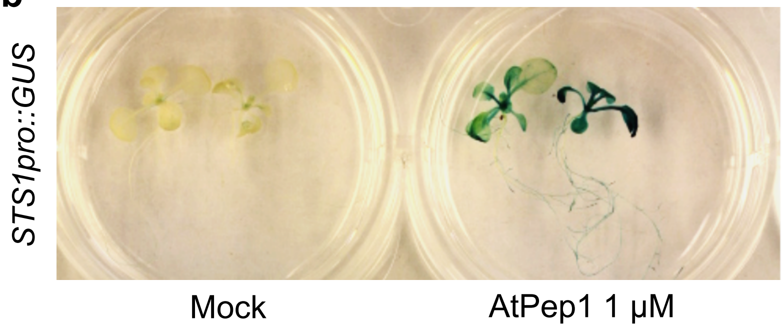


**Extended Data Fig.5 | *STS1* is induced in response to AtPep1 treatment.**

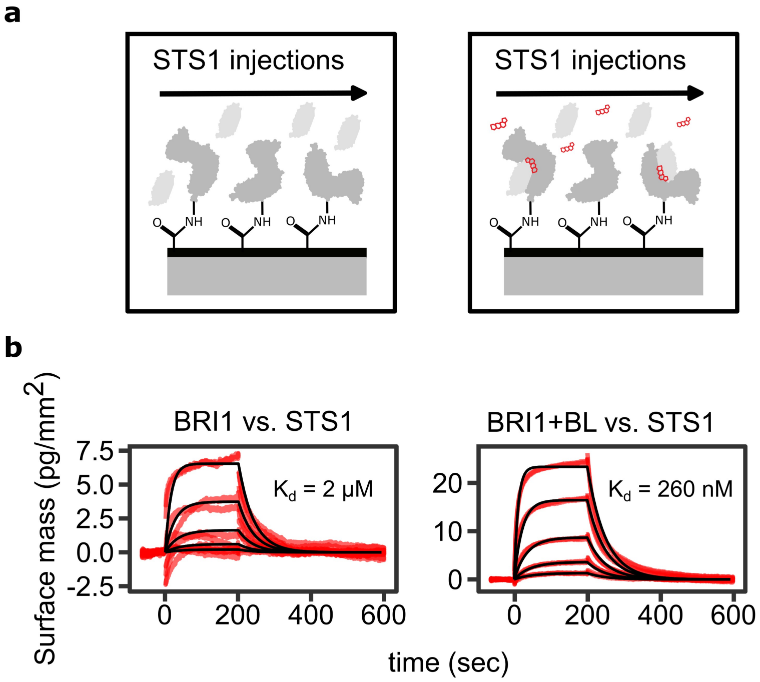


**Extended Data Fig. 6| Brassinolide enhances STS1 binding to the BRI1 ectodomain**

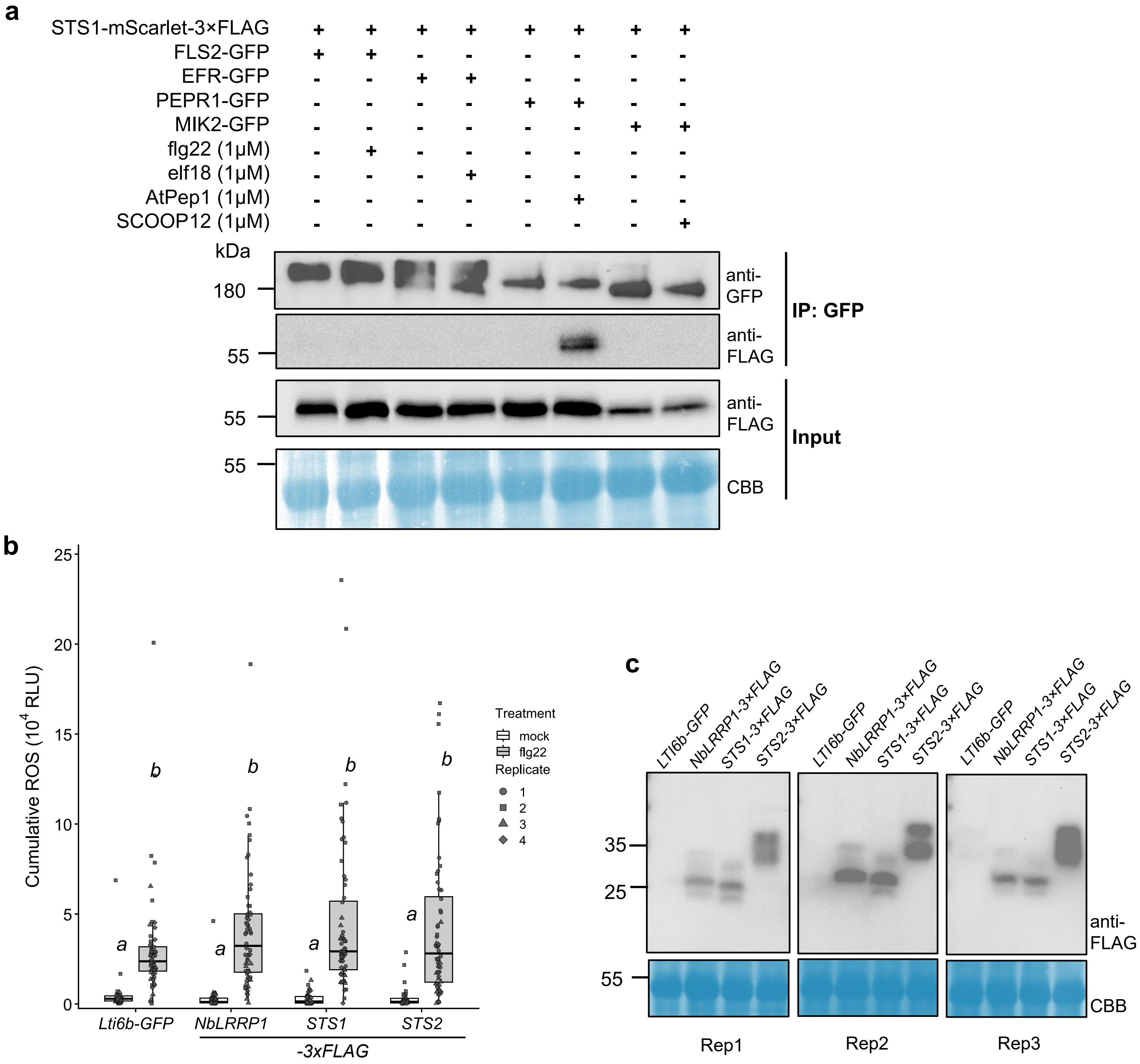



**Extended Data Fig. 7 | STS1 associates with PEPR1 but not with subfamily XII immune receptors and does not affect flg22-induced ROS production.**

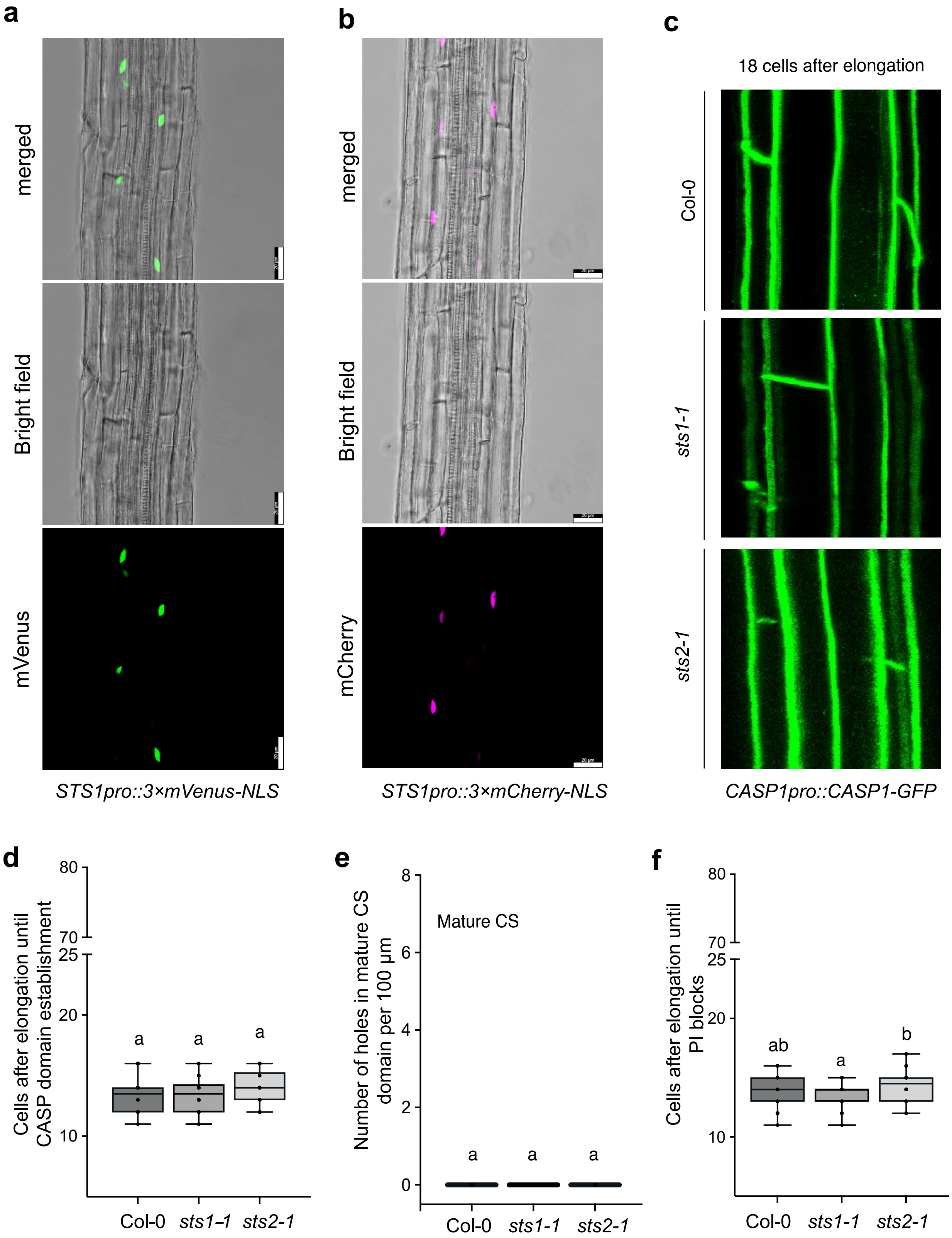


**Extended Data Fig.8 | *STS1* is expressed in the endodermis, and *sts* mutants form a functional Casparian strip.**

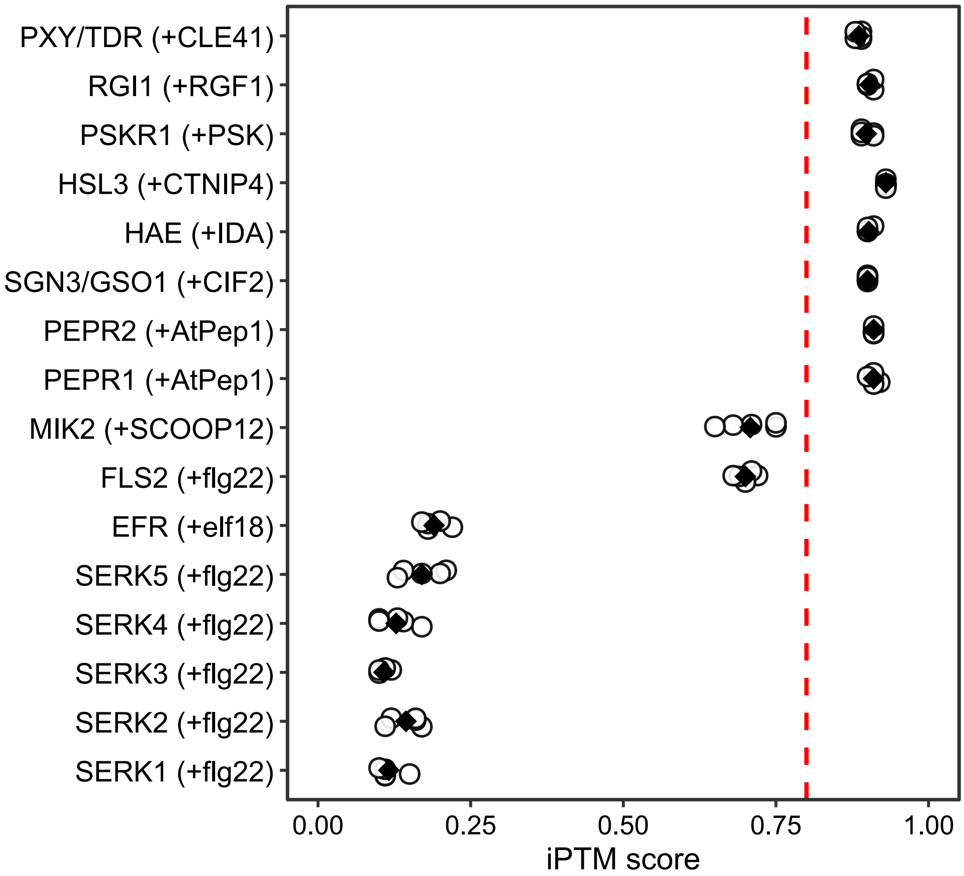


**Extended Data Fig. 9 | AlphaFold 3 predictions of STS1 ectodomains of SERK co-receptors and subfamily-XII receptors.**

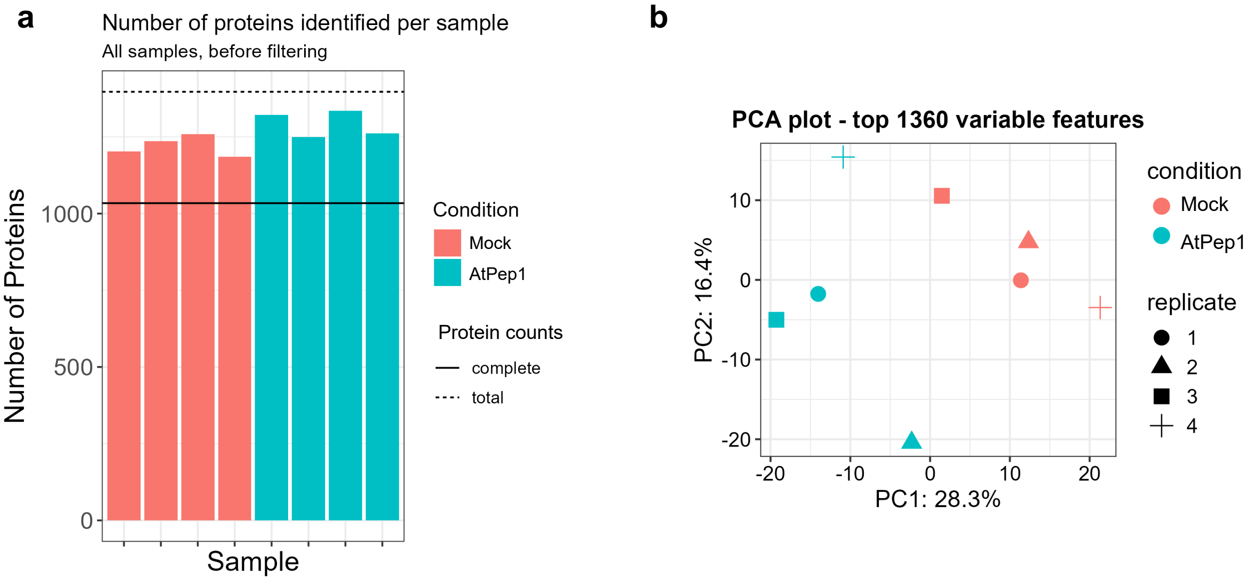



**Supplementary Fig.1 | Depth and reproducibility of the AE-MS analysis. a,** Number of proteins identified in each sample after filtering, for mock-treated (red) and AtPep1-treated (blue) samples. The solid line indicates the number of proteins quantified in all samples and the dashed line the total number of proteins identified across the dataset. **b**, Principal component analysis (PCA) of [log2-transformed, normalised] protein intensities using all 1,360 quantified proteins. Colours indicate treatment and symbols indicate biological replicates. The percentage of variance explained by each principal component is shown on the axes. Samples are PEPR1-GFP affinity purifications (GFP-Trap) from *pepr1 pepr2/pRPS5A::PEPR1-GFP* seedlings treated with mock or 1 µM AtPep1 for 5 min; n = 4 biological replicates per condition. Filtering criteria and growth conditions are described in Methods.

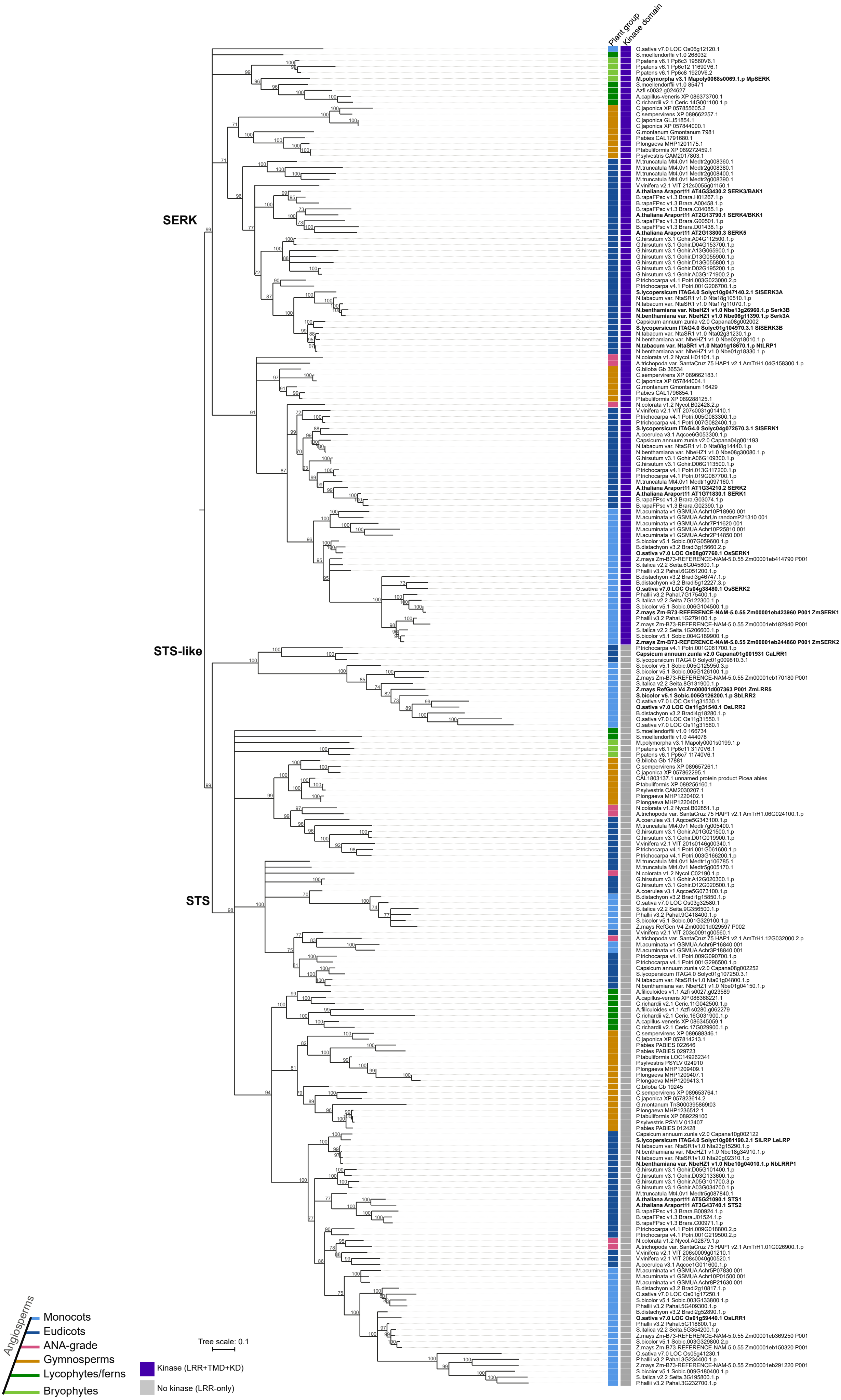


**Supplementary Fig.2 | Phylogenetic tree of STS and SERK family proteins.** Rectangular representation of the labelled phyogentic tree shown in Fig. 1**c**. The tree is rooted between the SERK clade and the STS and STS-like clades. Numbers at nodes are bootstrap support values (%); nodes with support below 70% were collapsed. Proteins discussed in the text are shown in bold.Colored boxes indicate the plant group/linage and the presence or absence of kinase- and transmembranle domains, (KD+TMD, respectively), only the LRR ectodomain (LRR-only, grey).

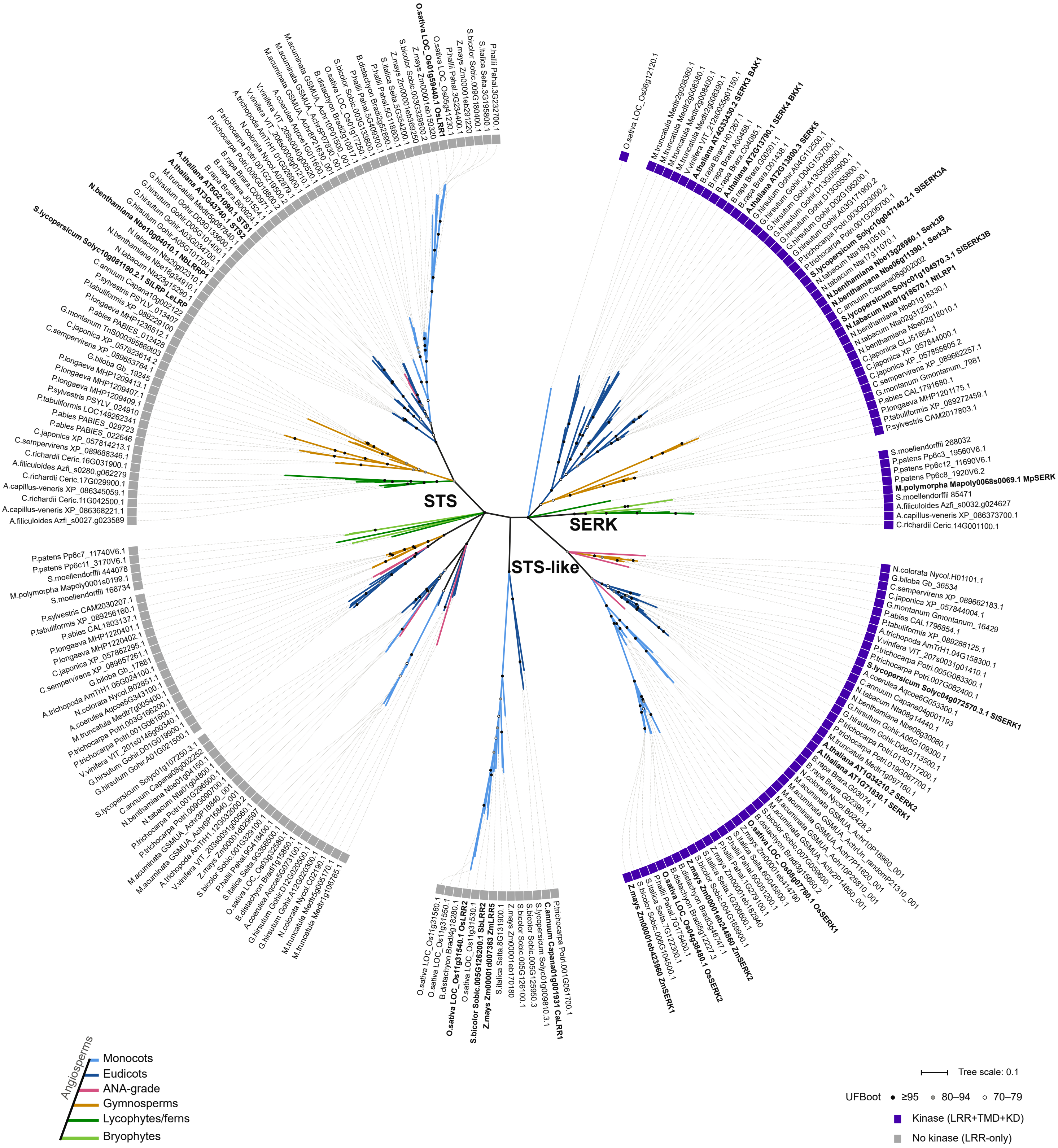


**Supplementary Fig.3 | Unrooted phylogenetic tree of STS and SERK family proteins, with all sequences labelled.** Unrooted representation of the phylogenetic tree shown in Fig. 1c with all sequence names arranged around the tree. Branch colors indicate plant lineage/group. The box next to each sequence name shows whether the protein contains transmembrane and kinase domains or only the LRR ectodomain. Dots at nodes show bootstrap support (black, ≥95%; grey, 80–94%; open, 70–79%); nodes with support below 70% were collapsed.

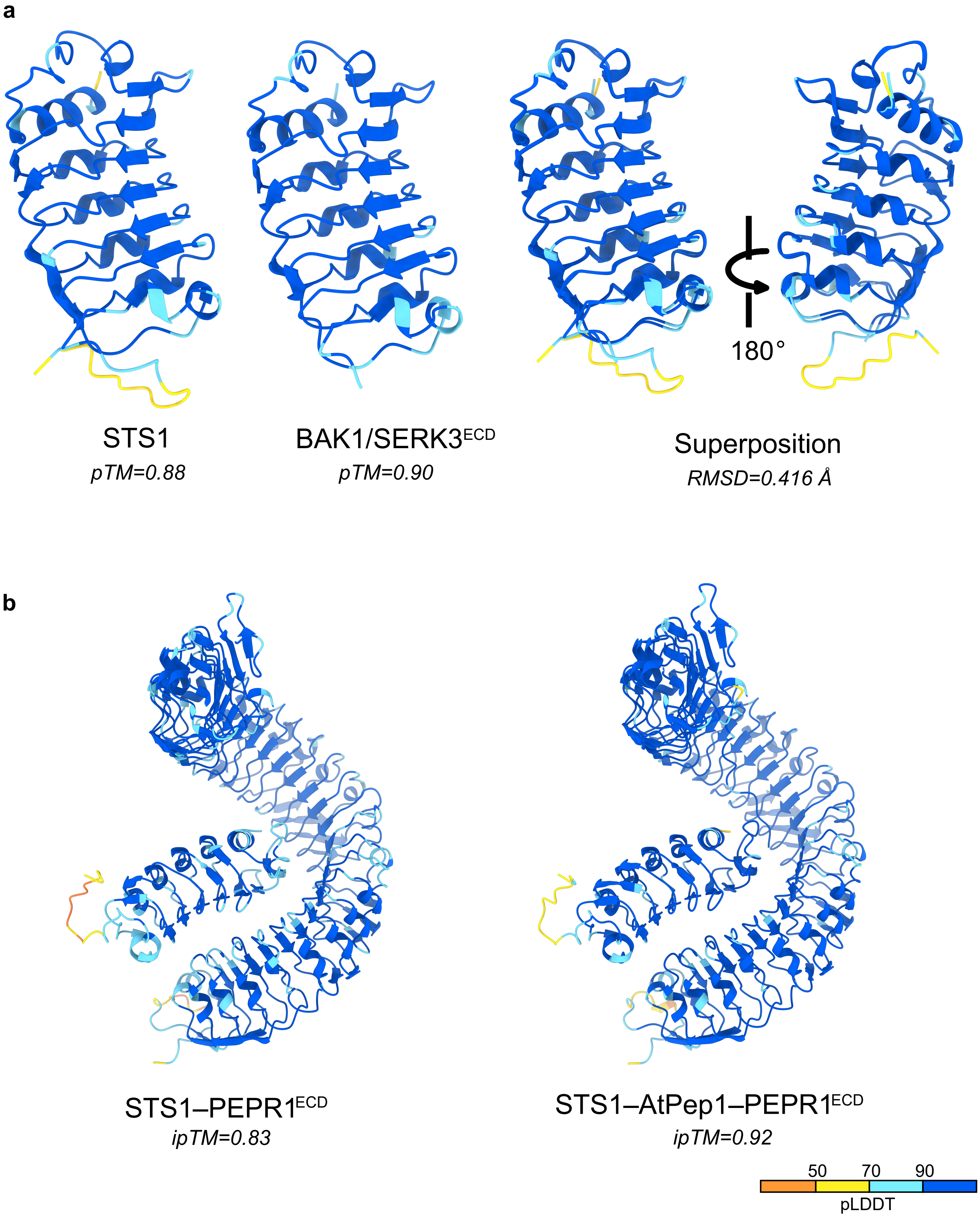


**Supplementary Fig. 4 | AlphaFold 3 confidence metrics for the STS1 and BAK1 models and for STS1–PEPR1 complexes predicted with and without AtPep1.**

**a**, Models of mature STS1 and of $BAK1^{ECD}$ shown in Fig. 1**c**, colored by per-residue pLDDT. pLDDT is reported on a scale of 0 to 100, with higher values indicating higher confidence. **b**, Models of the STS1–$PEPR1^{ECD}$ complex predicted in the absence (left) and presence (right) of AtPep1, colored by per-residue pLDDT. ipTM values are 0.83 and 0.92, respectively. In both panels the top-ranked model of five diffusion samples from a single seed is shown

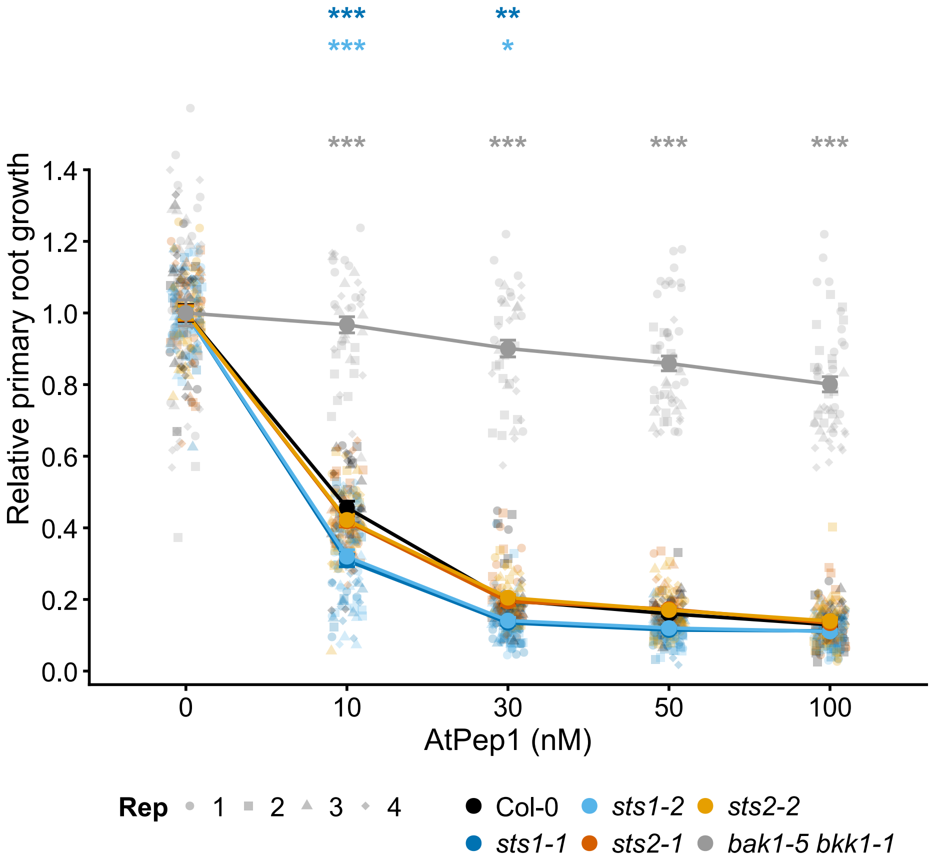


**Supplementary Fig. 5 | Primary root growth response to increasing concentrations of AtPep1.** Primary root growth of seedlings on 0 (mock), 10, 30, 50 and 100 nM AtPep1. Values are relative to the mean growth of the same genotype on mock. Faded small symbols show individual roots (n = 12-24 roots per genotype and concentration per experiment). Medium symbols show the mean of each of four independent experiments, and symbol shape indicates the experiment. Large circles connected by lines show the mean across all roots, with error bars indicating SE. Statistical significance was determined by two-way ANOVA (genotype × concentration, with experiment as a blocking factor) followed by Dunnett’s test comparing each genotype with Col-0 at each AtPep1 concentration. Asterisks above the plot are coloured by genotype and indicate significant differences from Col-0 ($*P < 0.05$, $**P < 0.01$, $***P < 0.001$). Concentrations without an asterisk were not significantly different. *bak1-5 bkk1-1* served as a negative control.
